# Engineering conditional interference of gibberellin signalling to enhance warm-submergence tolerance in plants

**DOI:** 10.64898/2026.12.03.771177

**Authors:** Yuming He, Yi Sun, Ximena Chirinos, Marcelle Ferreira Silva, Vinay Shukla, Francesco Licausi

## Abstract

Flooding threatens plant survival, yet how temperature influences submergence tolerance remains poorly understood. Here, we identify temperature-dependent growth regulation as a potential determinant of flooding tolerance. In *Arabidopsis thaliana*, low temperature markedly improved survival, whereas elevated temperature intensified injury despite broadly conserved hypoxia-responsive transcription. Warm submergence enhanced growth-promoting hormone responses and stimulated growth, whereas constitutive repression of GA signalling improved survival, suggesting a trade-off between growth and flooding tolerance. To overcome this trade-off, we engineered SynGAI (Synthetic GAI system), a multilayer synthetic genetic circuit integrating temperature and oxygen signals to preferentially restrict growth during warm submergence. SynGAI restricted petiole elongation and promoted starch retention during warm submergence, improving flooding tolerance in Arabidopsis while maintaining normal growth under favourable conditions. Its application in the oilseed crop *Camelina sativa* further demonstrated the potential to extend this synthetic biology approach beyond model plants. Together, our findings highlight the potential of synthetic biology to integrate multiple environmental signals into adaptive plant responses, providing a versatile strategy for engineering crop resilience.

## Introduction

Flooding is a major environmental stress that threatens plant survival and agricultural productivity. During complete submergence, gas exchange is severely restricted because gases diffuse approximately 10,000 times more slowly in water than in air^1^. Consequently, oxygen limitation impairs mitochondrial respiration, while reduced carbon dioxide availability and light penetration constrain photosynthesis, leading to energy deficits that compromise plant growth and survival^2, 3^. Plant tolerance to submergence depends on the ability to maintain essential metabolic processes during flooding and resume normal growth following water recession.

Climate change is altering precipitation patterns and increasing the frequency and intensity of extreme weather events, exposing plants to flooding under increasingly variable environmental conditions^4, 5, 6^. Temperature is particularly relevant because it influences plant metabolic activity and physiological responses to environmental stress. Elevated temperatures may increase respiratory demand when oxygen availability restricts energy production, potentially exacerbating energy deficits, whereas low temperatures may suppress metabolic activity while imposing additional cold-related constraints^7^. Consequently, flooding combined with temperature stress may elicit physiological responses distinct from those triggered by either stress alone. Previous studies have demonstrated temperature-dependent differences in flooding-induced injury, photosynthetic performance and hypoxia-responsive gene expression. For example, waterlogging in *Arabidopsis thaliana* caused less severe injury at 16°C than at 22°C or 28°C, accompanied by reduced lipid peroxidation and better maintenance of photosynthetic performance^7, 8, 9^. However, unlike waterlogging, complete submergence restricts gas exchange throughout the plant, imposing distinct physiological and metabolic constraints. How temperature shapes molecular and physiological responses to these constraints and thereby determines plant survival during complete submergence remains poorly understood.

Plants have evolved sophisticated mechanisms to perceive oxygen availability and coordinate adaptive responses to hypoxia. In *Arabidopsis thaliana*, group VII ETHYLENE RESPONSE FACTOR (ERFVII) transcription factors are regulated by the oxygen-dependent Cys/Arg N-degron pathway^10,11^. Under aerobic conditions, PLANT CYSTEINE OXIDASE (PCO) enzymes catalyse the oxidation of exposed N-terminal cysteine residues, promoting ERFVII degradation^12^. Under hypoxia, ERFVII proteins become stabilised and activate transcriptional responses that support adaptation to oxygen limitation, including fermentative metabolism^10, 11^. This oxygen-sensing pathway provides a molecular framework for understanding how plants perceive and respond to oxygen deprivation during flooding.

Here, we investigated how temperature influences submergence responses in *Arabidopsis thaliana* by integrating physiological and transcriptomic analyses across contrasting temperatures. Our results indicated temperature-dependent differences in growth-promoting transcriptional responses in GA signalling and identified growth regulation as a potential determinant to warm-submergence tolerance. Building on these findings, we applied a synthetic biology approach to engineer temperature- and oxygen-responsive regulation aimed at improving flooding tolerance based on the integration of transcriptional, translational and posttranslational regulatory mechanisms. We evaluated this strategy in Arabidopsis and the oilseed crop *Camelina sativa* to explore its potential for broader agricultural application.

## Results

### Temperature significantly impacts flooding tolerance in *Arabidopsis thaliana*

To investigate the effect of temperature on flooding tolerance in *Arabidopsis thaliana*, we grew plants in transparent, autoclavable polycarbonate vessels to minimise variation in mineral composition and microbial communities associated with soil-grown plants. Two-week-old plants were pre-acclimated at 4°C, 22°C, or 28°C for 8 h before treatment. These temperatures were selected to represent cool, moderate, and warm conditions under which Arabidopsis may experience flooding. Following temperature acclimation, plants were subjected to complete submergence at the corresponding temperature for four days, followed by three days of reoxygenation (**Fig. 1a**). Air control plants were maintained under the same temperature conditions in the dark without submergence.

**Figure 1.**
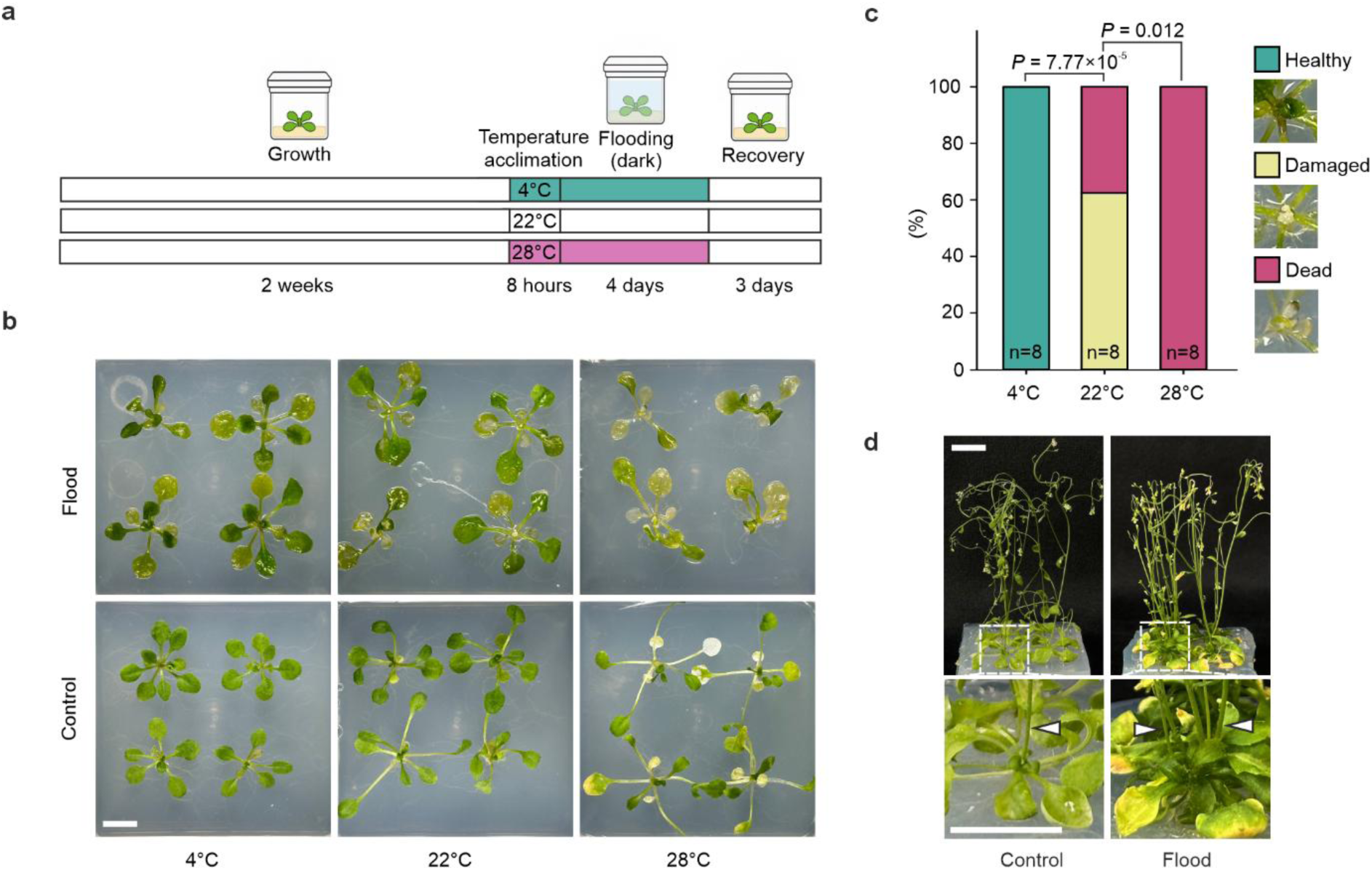
Temperature influences flooding tolerance in *Arabidopsis thaliana*. (**a**) Experimental design for the flooding tolerance assay. Fourteen-day-old seedlings were subjected to complete submergence at 4°C, 22°C or 28°C for four days, followed by three days of reoxygenation. Non-submerged control plants were maintained under the corresponding temperature and dark conditions. (**b**) Representative phenotypes of control and submerged plants across the three temperature treatments following reoxygenation. Scale bar, 2 cm. (**c**) Quantification of the flooding tolerance phenotypes shown in **b** at 4°C, 22°C, and 28°C. Plants were classified as healthy, damaged (primary shoot apical meristem damaged), or dead following recovery. n = 8. The proportion of healthy plants was compared between 4°C and 22°C, and the proportion of dead plants was compared between 22°C and 28°C, using one-sided Fisher’s exact tests. Exact *P* values are shown. (**d**) Representative later-stage phenotypes of plants surviving submergence at 22°C, 4 weeks after reoxygenation, showing impaired primary shoot apical meristem development, loss of apical dominance and increased lateral branching. Arrowheads indicate branches in control and submerged plants. Scale bar, 2 cm.

Under aerobic control conditions, plants exhibited visible temperature-dependent phenotypes (**Fig. 1b**). Plants maintained at 4°C retained a compact rosette, consistent with the reduced rosette growth previously observed during cold acclimation in Arabidopsis^13^, whereas those at 28°C showed slight leaf yellowing, consistent with accelerated chlorophyll loss at elevated ambient temperature^14^. These visible differences confirmed that the temperature treatments were physiologically effective under our experimental conditions, providing a basis for assessing how temperature modifies the response to submergence.

Flooding tolerance differed markedly among temperature treatments (**Fig. 1b, c**). All plants submerged at 4°C survived and recovered normally after reoxygenation, whereas almost all plants submerged at 28°C failed to recover and died. At 22°C, 62.5% of the plants survived; however, these exhibited loss of the primary shoot apical meristem (SAM) activity (**Fig. 1b, c**). During the early recovery period, newly emerging leaves at the centre of the rosette were bleached and failed to develop (**Fig. 1b**). At the reproductive stage, these plants exhibited loss of apical dominance and produced multiple lateral branches, consistent with loss of primary SAM function (**Fig. 1d**).

Together, these results showed that temperature significantly impacts flooding tolerance in Arabidopsis. Low temperature enhanced survival following submergence, whereas elevated temperature reduced flooding tolerance. At ambient temperature, plants exhibited an intermediate survival rate, further demonstrating the strong temperature dependence of the flooding response.

### Transcriptome analysis reveals extensive interactions between temperature and flooding responses

To identify molecular processes associated with the contrasting survival phenotypes, we profiled transcriptomes after 36 h of submergence or matched control treatment at 4°C, 22°C, and 28°C (**Fig. 2a**). Principal component analysis separated flooding from controls along PC1 (59.3% of variance) and temperatures along PC2 (23.0%; **Fig. 2b**). Differentially expressed genes (DEGs) were identified using adjusted P < 0.01 and |log₂ fold change| > 2 (**Supplementary Table 1**).

**Figure 2.**
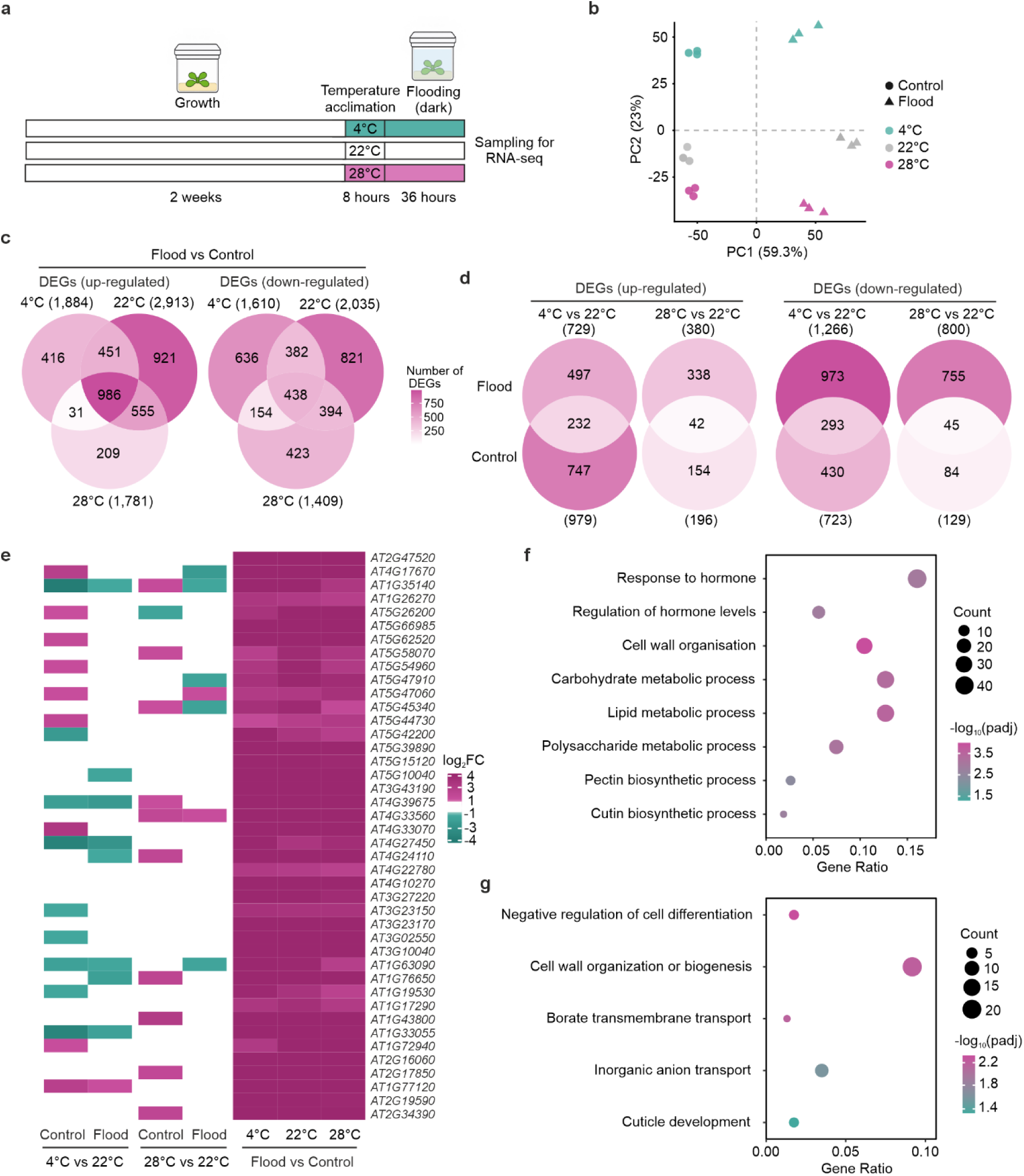
Temperature and flooding interact to reshape transcriptional responses. (**a**) Experimental design for RNA-seq analysis of *Arabidopsis thaliana* plants subjected to 36 h of complete submergence or non-submerged control conditions at 4°C, 22°C and 28°C. (**b**) Principal component analysis (PCA) of RNA-seq samples. PC1 and PC2 explain 59.3% and 23.0% of the total variance, respectively. (**c**) Venn diagrams showing shared and temperature-specific upregulated and downregulated flooding-responsive genes at 4°C, 22°C and 28°C, identified by comparing submerged plants with their corresponding non-submerged controls. (**d**) Venn diagrams showing shared and condition-specific upregulated and downregulated temperature-responsive genes at 4°C and 28°C relative to 22°C under control and flooding conditions. For **c** and **d**, differentially expressed genes were defined by an adjusted *P* < 0.01 and |log₂ fold change| > 2. Numbers indicate gene counts, and colour intensity represents the number of genes in each intersection. (**e**) Expression patterns of 42 core hypoxia-responsive genes across temperature and flooding conditions. The first four columns show temperature-dependent expression differences (4°C or 28°C versus 22°C) under control and flooding conditions, whereas the final three columns show flooding responses relative to the corresponding control at each temperature. Magenta and teal indicate up- and downregulation, respectively, with colour intensity representing log₂ fold change. Genes meeting both adjusted *P* ≤ 0.05 and |log₂ fold change| ≥ 1 are coloured; all other results are shown in white. (**f**) Gene Ontology (GO) enrichment analysis of genes specifically induced by elevated temperature (28°C versus 22°C) under flooding, excluding genes showing corresponding induction under control conditions. (**g**) GO enrichment analysis of genes specifically induced by low temperature (4°C versus 22°C) under flooding, excluding genes showing corresponding induction under control conditions. For **f** and **g**, dot size indicates the number of genes associated with each GO term, dot colour represents −log₁₀(adjusted *P*), and gene ratio indicates the proportion of genes associated with each GO term in the analysed gene set.

The flooding response included both shared and temperature-specific genes. At 22°C, 2,913 genes were upregulated and 2,035 downregulated; at 4°C, 1,884 and 1,610; and at 28°C, 1,781 and 1,409, respectively. A conserved set of 986 upregulated and 438 downregulated genes was shared across all temperatures, while additional DEGs were unique to individual conditions (**Fig. 2c**, **Supplementary Table 1**). Comparisons of temperatures within air and submerged plants further revealed that flooding changed the breadth and direction of temperature-responsive transcription, particularly increasing the extent of downregulation at 28°C relative to 22°C (**Fig. 2d**, **Supplementary Table 1**).

We next assessed 42 core hypoxia-responsive genes induced under flooding at 22°C. Their activation was broadly retained at both 4°C and 28°C, despite quantitative changes in expression relative to 22°C (**Fig. 2e**). Thus, the strong variation in survival could not be explained simply by the presence or absence of a core hypoxia transcriptional response. We therefore examined genes induced specifically under warm or cold submergence after excluding corresponding temperature induction in air. At 28°C, the warm-specific set was enriched in hormone responses, cell-wall organisation and carbohydrate-related metabolic processes (**Fig. 2f**, **Supplementary Table 2**). At 4°C, enriched terms included negative regulation of cell differentiation, cell wall organisation, transport and cuticle development (**Fig. 2g**, **Supplementary Table 3**). These signatures suggested contrasting regulation of developmental and metabolic processes under warm and cold submergence.

### Temperature-dependent GA-associated gene expression and growth accompany warm-submergence tolerance

As the GO analysis indicated that hormone-related processes were enriched among genes induced during warm submergence, we specifically examined the expression of genes involved in the metabolism and signalling of growth-related hormones. Gibberellin (GA), auxin and brassinosteroid (BR) have previously been implicated in the regulation of temperature-dependent growth in Arabidopsis^15, 16^. GA signalling and metabolism genes appeared especially affected by temperature during flooding: *GIBBERELLIN 3-OXIDASE 1* (*GA3OX1*), which contributes to bioactive GA production, was upregulated at 28°C relative to 22°C under flooding, whereas *GIBBERELLIN 20-OXIDASE 2* (*GA20OX2*)^17^ was downregulated at 4°C. Transcripts of GA transport-associated genes^18, 19^ also showed contrasting responses across temperatures (**Fig. 3a**). Among genes encoding DELLA signalling components, *GIBBERELLIN INSENSITIVE* (*GAI*) was upregulated at 28°C but downregulated at 4°C relative to 22°C under submergence. Genes encoding the growth-associated transcription factors PHYTOCHROME INTERACTING FACTOR 3 (PIF3), PIF4 and PIF6^20, 21, 22, 23^, together with downstream target genes including *PHYTOCHROME INTERACTING FACTOR 3-LIKE 1* (*PIL1*), *ARABIDOPSIS THALIANA HOMEOBOX 2* (*ATHB2*) and members of the *SMALL AUXIN UP RNA* (*SAUR*) family^22, 24, 25, 26^, generally showed higher transcript levels at 28°C than at 22°C during submergence (**Fig. 3b**). Comparisons with non-submerged controls indicated that several of these genes were repressed by flooding at 22°C, with this repression partly alleviated at 28°C (**Supplementary Fig. 1a, b**). Together, these findings reveal distinct temperature-dependent transcriptional responses in GA metabolism and signalling pathways during submergence.

**Figure 3.**
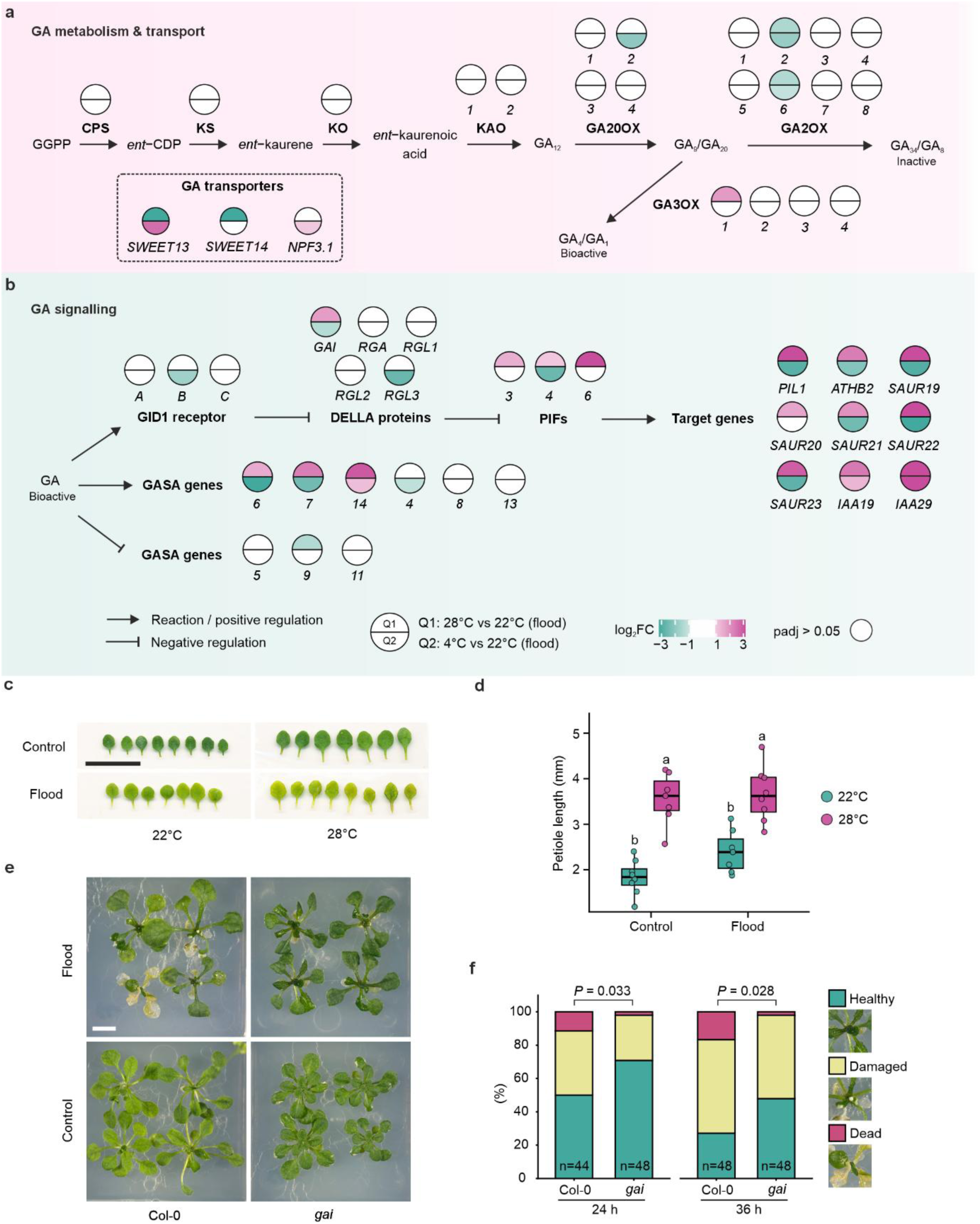
Temperature-dependent GA signalling and growth regulation influence submergence tolerance. (**a**) Transcriptional regulation of genes involved in gibberellin (GA) biosynthesis, deactivation and transport. (**b**) Transcriptional regulation of components of the GID1–DELLA signalling pathway and selected downstream target genes. For **a** and **b**, each gene is represented by a circle divided into two halves: the upper half shows submerged plants at 28°C versus 22°C, and the lower half shows submerged plants at 4°C versus 22°C. Magenta and teal indicate up- and downregulation, respectively, with colour intensity representing log₂ fold change. Genes meeting both adjusted *P* ≤ 0.05 and |log₂ fold change| ≥ 1 are coloured; all other results, including missing values, are shown in white. Arrows indicate reaction steps or positive regulation, whereas blunt-ended lines indicate negative regulation. (**c**) Representative true leaves of Col-0 plants following five days under control or submergence conditions at 22°C and 28°C in the light. Leaves were collected immediately after treatment without a recovery period. (**d**) Quantification of petiole length of Col-0 plants under the four treatment conditions shown in **c**. Boxes indicate the median and interquartile range, and individual biological replicates are shown as points (n = 7–8 per group). Statistical significance was assessed using one-way ANOVA followed by Tukey’s honestly significant difference (HSD) test. Groups not sharing a letter are significantly different (*P* < 0.05). (**e**) Representative phenotypes of Col-0 and the GA-insensitive *gai* mutant following submergence at 28°C and subsequent recovery, together with corresponding non-submerged controls. (**f**) Quantification of flooding-tolerance phenotypes of Col-0 and *gai* following 24 h or 36 h of submergence at 28°C. Plants were classified as healthy, damaged (primary shoot apical meristem damaged) or dead following recovery. Sample sizes are indicated within the bars (n = 44–48 plants per genotype and treatment). The proportions of healthy plants were compared between Col-0 and *gai* separately at 24 h and 36 h using one-sided Fisher’s exact tests. *P* values were not adjusted for multiple comparisons; exact *P* values are shown above the bars.

Auxin- and BR-associated genes also showed distinct temperature-dependent transcriptional responses during submergence. In the major TRYPTOPHAN AMINOTRANSFERASE OF ARABIDOPSIS (TAA)/TRYPTOPHAN AMINOTRANSFERASE RELATED (TAR)–YUCCA (YUC) auxin biosynthetic pathway^27^, *YUCCA2* (*YUC2*) and *YUC9* showed higher expression at 28°C but lower expression at 4°C relative to 22°C under submergence (**Supplementary Fig. 2a**). Several auxin transport-associated genes, including members of the *PIN-FORMED* (*PIN*), *AUXIN1/LIKE-AUX1* (*AUX/LAX*) and *PIN-LIKES* (*PILS*) families^28^, were also differentially regulated. Notably, *YUC2*, *YUC9*, *PIN3*, *PIN4*, *PIN7*, *AUX1* and *LAX1* were repressed by submergence at 22°C, whereas their expression was higher at 28°C under submergence, indicating that elevated temperature partially counteracted flooding-associated transcriptional repression (**Supplementary Fig. 3a**). The canonical TRANSPORT INHIBITOR RESPONSE 1/AUXIN SIGNALING F-BOX (TIR1/AFB)–Aux/IAA–AUXIN RESPONSE FACTOR (ARF) pathway regulates auxin-responsive transcription through auxin-dependent turnover of Aux/IAA repressors^29, 30, 31^. Temperature-dependent differences occurred among Aux/IAA genes and downstream targets (**Supplementary Fig. 2b**), including the growth-associated genes *BES1-INTERACTING MYC-LIKE 1* (*BIM1*), *ILI1 BINDING BHLH 1* (*IBH1*), *PACLOBUTRAZOL RESISTANCE 5* (*PRE5*) and *SAUR19–23* and the cell-wall-associated genes *PECTIN ACETYLESTERASE 9* (*PAE9*), *PECTIN METHYLESTERASE INHIBITOR 7* (*PMEI7*), *XYLOGLUCAN ENDOTRANSGLUCOSYLASE/HYDROLASE 8* (*XTH8*) and *ENDO-β-MANNANASE 7* (*MAN7*)^25, 32^. Several of these targets were suppressed by submergence at 22°C but expressed more highly at 28°C under submergence (**Supplementary Fig. 3b**). Consistent with the transcriptomic differences, histochemical DR5::GUS^33^ staining provided complementary support for altered auxin-responsive reporter activity during elevated-temperature submergence (**Supplementary Fig. 3c**).

BR-associated genes showed a related but distinct pattern. Several BR biosynthetic genes^34^, including *CONSTITUTIVE PHOTOMORPHOGENESIS AND DWARFISM* (*CPD*), *ROTUNDIFOLIA3* (*ROT3*), *CYTOCHROME P450 85A1* (*CYP85A1*) and *CYP85A2*, showed higher expression at 28°C but lower expression at 4°C relative to 22°C under submergence (**Supplementary Fig. 4a**). Canonical BR signalling involves BRASSINOSTEROID INSENSITIVE 1 (BRI1) and BRI1-ASSOCIATED RECEPTOR KINASE 1 (BAK1) receptor complexes and the regulation of BRASSINAZOLE RESISTANT 1 (BZR1) transcription factors^34, 35, 36^. Relatively few core signalling components showed increased transcript levels at 28°C, whereas numerous previously described BZR1/BES1-associated targets, including the auxin- and GA-related genes *PIN4*, *PIN7*, *SAUR19–23* and *GIBBERELLIN-STIMULATED ARABIDOPSIS 6* (*GASA6*), showed higher expression^29, 30, 37, 38^ (**Supplementary Fig. 4b**). Comparisons across control and submergence conditions further revealed that BR biosynthetic genes such as *CPD*, *ROT3*, *CYP85A1* and *CYP85A2* were repressed by submergence at 22°C, whereas this repression was partially alleviated at 28°C (**Supplementary Fig. 5a**). Similarly, many downstream BR-associated genes were suppressed by submergence at 22°C but showed higher expression during warm submergence (**Supplementary Fig. 5b**). Together, these results highlight temperature-dependent regulation of GA-, auxin- and BR-associated transcription, with overlapping growth-related targets but distinct responses among their biosynthetic and signalling components. We thus hypothesised that differences in growth rate regulation, and consequently in metabolic expenditure, during flooding are likely to play a major role in determining plant survival after the stress has ceased.

We next examined whether these transcriptional changes were accompanied by altered plant growth. Col-0 leaves were assessed after five days under control or submergence conditions at 22°C and 28°C in the light, unlike the dark-submergence tolerance experiments. Petiole length was longer at 28°C than at 22°C under both treatments (**Fig. 3c, d**). To test whether restricting GA- or growth-promoting signalling could enhance tolerance, we examined the GA-insensitive *gai* mutant. In the canonical GA pathway, bioactive GA promotes formation of the GA–GIBBERELLIN INSENSITIVE DWARF 1 (GID1)–DELLA complex and subsequent DELLA degradation, relieving repression of growth^39^. The *gai* allele encodes a GA-insensitive GAI protein lacking the DELLA domain required for GA-dependent degradation, resulting in constitutive growth repression and a dwarf phenotype^40^. DELLA proteins interact with PIFs and BZR1 growth-regulatory networks, providing a mechanistic link to the transcriptional responses observed in our previous experiment (**Fig. 3a**)^20, 32, 41, 42, 43^. The *gai* mutant exhibited a more compact rosette than Col-0 under non-submerged conditions (**Supplementary Fig. 6a, b**). Following 24 or 36 h of dark submergence at 28°C, it displayed a significantly higher proportion of healthy plants after recovery than Col-0 (**Fig. 3e, f**). These results supported our view that temperature-dependent growth regulation impacts significantly tolerance under warm submergence, and this effect can be, at least partly, reversed by genetic manipulation of hormone signalling.

### Design and engineering of a multilayer temperature–hypoxia AND-gate circuit

Constitutive DELLA-mediated growth repression improved warm-submergence recovery but also severely reduced growth under control conditions (**Supplementary Fig. 6a, b**). This gain-of-function mutation is also known to cause additional adverse phenotypes, including delayed flowering can be delayed, floral defects, reduced fertility and seed germination^44, 45^. We therefore sought to restrict accumulation of the GA-insensitive gai output preferentially to combined elevated temperature and low oxygen^46^. Our synthetic design integrated regulation at transcriptional, translational and posttranslational levels (**Fig. 4a**). A promoter containing HEAT SHOCK ELEMENTS (HSEs), including sequences derived from the *DRE-BINDING PROTEIN 2A* (*DREB2A*) and *HEAT SHOCK PROTEIN 17.4* (*HSP17.4A*) regulatory regions, provided temperature-responsive transcription; HSE-dependent heat-shock regulation and the contribution of HSFs to *DREB2A* expression have been described previously^32, 34, 47^. A hypoxia-responsive promoter element (HRPE) within an *ALCOHOL DEHYDROGENASE 1* (*ADH1*)-derived 5′ untranslated region (UTR) provided a hypoxia-associated transcriptional module; HRPE-mediated ERFVII regulation and its use in synthetic reporters have been characterised^48, 49^. A short sequence from *PIF7* 5′ UTR was incorporated for temperature-responsive translational regulation, based on its previously described RNA thermoswitch^50^. Finally, an N-terminal Cys2 degron derived from the N terminus of RELATED TO AP2 12 (RAP2.12) conferred oxygen-sensitive protein turnover through the plant N-degron pathway^11^. This layered architecture was intended to limit output under individual inputs while favouring accumulation when warmth and hypoxia occurred together.

**Figure 4.**
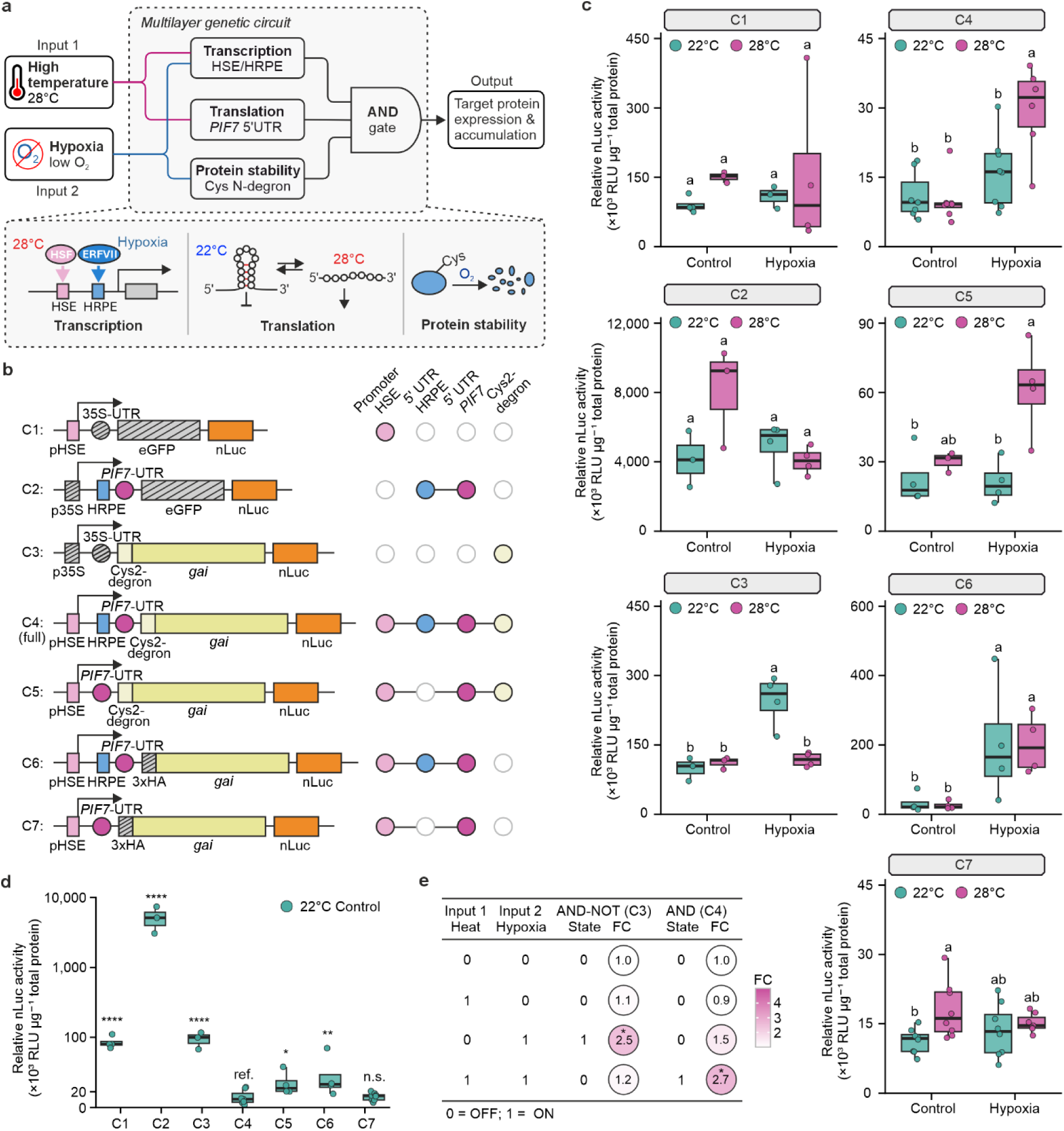
Engineering a temperature- and hypoxia-responsive AND-gate circuit in *Nicotiana benthamiana*. (**a**) Schematic representation of the multilayer synthetic AND-gate circuit integrating temperature- and oxygen-responsive regulation at transcriptional, translational and posttranslational levels. Elevated temperature (28°C) and hypoxia act as two inputs, with their simultaneous activation promoting target protein expression and accumulation. (**b**) Schematic representation of seven synthetic constructs (C1–C7) designed to assess the contributions of individual regulatory components. C4 represents the complete AND-gate circuit, whereas the remaining constructs contain individual regulatory modules or combinations lacking selected components. Filled and unfilled circles indicate the presence and absence of regulatory components, respectively. (**c**) Relative NanoLuc (nLuc) activities of constructs C1–C7 following transient expression in *N. benthamiana* leaves under control or hypoxic conditions at 22°C and 28°C. nLuc activities were normalised to total protein. Boxes indicate the median and interquartile range, and individual biological replicates are shown as points. Statistical significance was assessed separately for each construct using two-way ANOVA (temperature × oxygen; Type III sums of squares) on log₁₀-transformed nLuc activities, followed by Tukey’s honestly significant difference (HSD) test for comparisons among the four treatment conditions. Groups not sharing a letter are significantly different (*P* < 0.05). (**d**) Comparison of basal nLuc activities among constructs C1–C7 under the 22°C control condition. Statistical significance was assessed using one-way ANOVA on log₁₀-transformed nLuc activities followed by Dunnett’s multiple-comparison test, using C4 as the reference construct. Asterisks indicate significant differences from C4: \**P* < 0.05, \*\**P* < 0.01, \*\*\**P* < 0.001 and \*\*\*\**P* < 0.0001; n.s., not significant. (**e**) Truth-table representation of the responses of the AND-NOT control construct (C3) and the complete AND-gate construct (C4) to temperature and hypoxia inputs. Binary states indicate OFF (0) and ON (1). Circle colour indicates fold change (FC) in mean nLuc activity relative to the corresponding 22°C control condition, with the numerical FC shown within each circle. Asterisks indicate significant differences relative to the corresponding 22°C control condition (Tukey-adjusted *P* < 0.05).

We tested seven circuit designs (C1–C7) by transient expression in *Nicotiana benthamiana* using NanoLuc reporter activity normalised to total protein. These comprised individual regulatory modules, the complete circuit (C4) and variants lacking selected regulatory components (**Fig. 4b**; **Supplementary Table 4**). The module-control constructs showed condition-dependent reporter responses, but none reproduced the full pattern intended for combined warmth and hypoxia. Nevertheless, C4 displayed its greatest activity at 28°C under hypoxia, with low basal activity at 22°C in air (**Fig. 4c, d**). Its fold-change response across the four environmental input combinations was consistent with preferential AND-like activation, although residual output under individual inputs indicates graded rather than strictly Boolean behaviour (**Fig. 4e**).

Removing individual regulatory components altered the response patterns and reduced discrimination between the combined treatment and individual inputs (**Fig. 4c**). Collectively, these comparisons suggest that the HSE-containing promoter, RNA regulatory elements and Cys2 degron contribute complementary control over circuit output. The design and experimental responses are summarised in **Fig. 4a–e**; detailed construct identities are listed in **Supplementary Table 4**.

### SynGAI enhances warm-submergence tolerance without compromising growth under favourable conditions in *Arabidopsis thaliana*

The complete regulatory architecture was transferred into a stable SynGAI construct in which GA-insensitive gai was fused to a haemagglutinin (HA) tag (**Fig. 5a**). Western blotting detected the tagged protein predominantly following hypoxia, with greater accumulation under the combined 28°C and 1% O₂ treatment in the line examined; further independent transgenic lines showed related responses (**Fig. 5b**, **Supplementary Fig. 7a**). These results indicate that, although far from a perfect AND genetic circuit, environmentally responsive regulation of SynGAI can be maintained in stable Arabidopsis plants.

**Figure 5.**
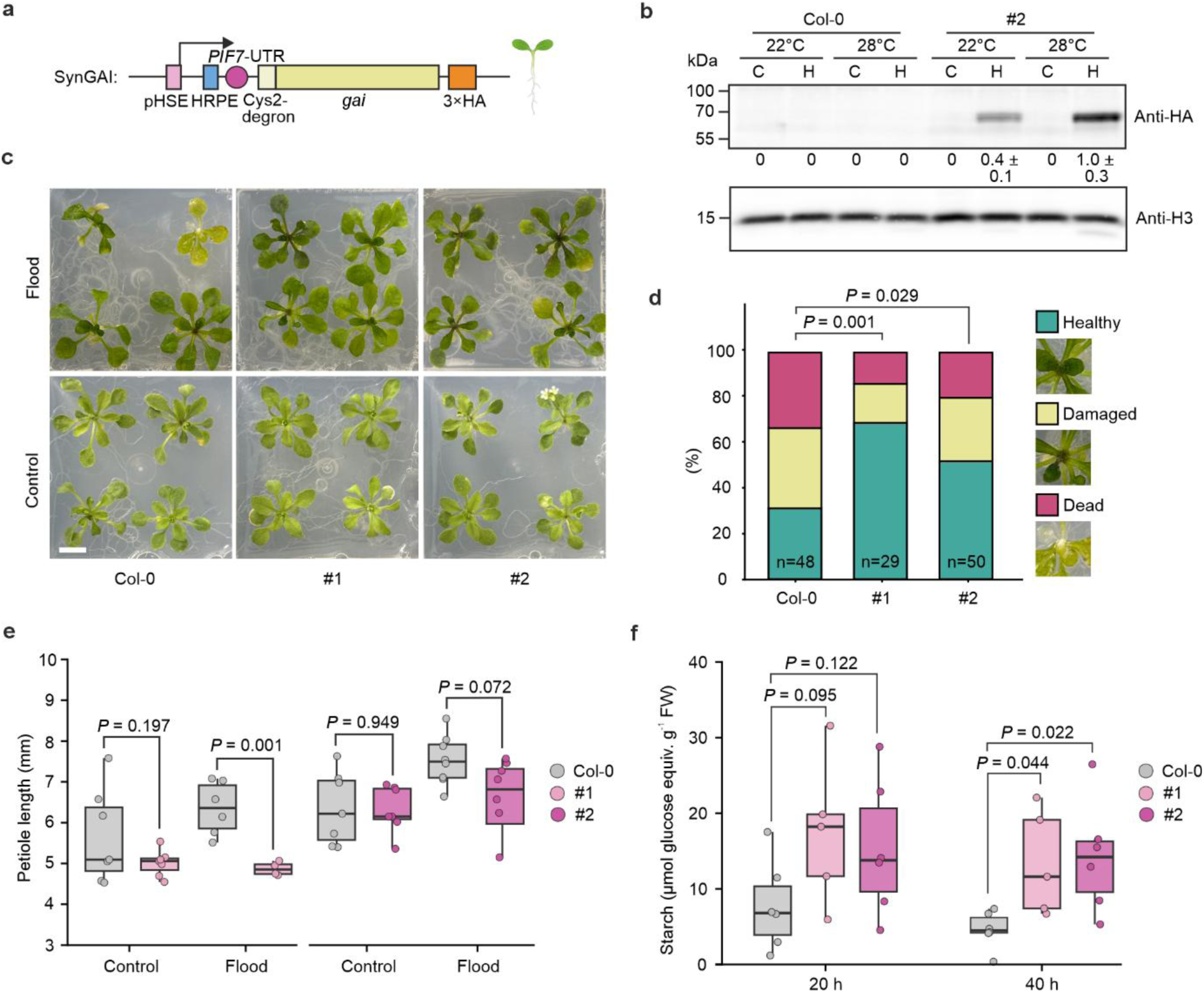
Characterisation of SynGAI transgenic Arabidopsis lines and their responses to elevated-temperature submergence. (**a**) Schematic representation of the synthetic GAI construct (SynGAI), comprising a heat-shock-element-containing promoter (pHSE), hypoxia-responsive promoter element (HRPE), *PIF7* 5′ untranslated region (UTR), Cys2 degron and GA-insensitive *gai* coding sequence fused to a 3×HA tag. (**b**) Western blot analysis of HA-tagged SynGAI accumulation in transgenic line #2 under control (C) or hypoxic (H; 1% O₂ for 5 h) conditions at 22°C and 28°C. Col-0 was included as a negative control, and histone H3 was used as a loading control. Relative SynGAI abundance was normalised to H3; values below the blots indicate mean ± s.d. from two independent experiments. (**c**) Representative phenotypes of Col-0 and two independent SynGAI transgenic lines (#1 and #2) following 24 h of submergence at 28°C in darkness and six days of recovery, together with corresponding non-submerged controls. Scale bar, 2 cm. (**d**) Quantification of flooding-tolerance phenotypes shown in **c**. Plants were classified as healthy, damaged (primary shoot apical meristem damaged) or dead following recovery (n = 29–50 plants per genotype). The proportion of healthy plants was compared between Col-0 and each transgenic line using one-sided Fisher’s exact tests without correction for multiple comparisons. Exact *P* values are shown. (**e**) Petiole lengths of third true leaves from Col-0 and SynGAI lines #1 and #2 following five days under control or submergence conditions at 28°C in the light. Leaves were collected immediately after treatment without a recovery period. (**f**) Starch contents of Col-0 and SynGAI lines #1 and #2 following 20 h and 40 h of submergence at 28°C in darkness, expressed as μmol glucose equivalents per gram fresh weight (FW). For **e** and **f**, boxes indicate the median and interquartile range, and individual biological replicates are shown as points. Each transgenic line was compared separately with Col-0 within the corresponding treatment or time point using two-sided Welch’s t-tests without correction for multiple comparisons. Exact *P* values are shown.

We next assessed recovery of SynGAI and wildtype plants following 24 h of dark submergence at 28°C. Two independent SynGAI lines showed higher fractions of healthy plants than Col-0 six days after warm flooding treatment (**Fig. 5c, d**). Both SynGAI lines exhibited shorter petioles than Col-0 following five days of submergence at 28°C under light conditions, with a significant reduction observed in line #1 (**Fig. 5e**). Notably, petiole elongation was not significantly affected under other conditions, including submergence at 22°C (**Supplementary Fig. 7b, c**), indicating that SynGAI preferentially restricts growth during warm submergence while maintaining normal growth under favourable conditions.

To investigate whether restricted growth during warm submergence was accompanied by changes in carbohydrate reserves, we measured starch and soluble sugar contents in Col-0 and SynGAI lines. SynGAI plants exhibited higher starch levels than Col-0 during warm submergence (**Fig. 5f**), potentially reflecting reduced carbohydrate consumption associated with restricted growth. In contrast, soluble sugar levels remained comparable between SynGAI lines and Col-0 (**Supplementary Fig. 7d**). These findings suggest that reduced growth in SynGAI lines may help preserve carbohydrate reserves, contributing to improved tolerance during prolonged warm submergence.

### SynGAI-associated improvement of warm-submergence recovery in Camelina

To evaluate transferability of the SynGAI strategy across other plant species, we introduced SynGAI into the oilseed crop *Camelina sativa*. Similar to Arabidopsis, wild-type *C. sativa* exhibited pronounced temperature-dependent sensitivity to submergence, suggesting that the detrimental effects of elevated temperature on flooding tolerance are conserved across these species. Following 24 h of submergence, all plants at 22°C recovered as healthy, whereas none at 28°C did. After 48 h, mortality was substantially higher at 28°C than at 22°C (**Fig. 6a, b**). Non-submerged plants maintained at the corresponding temperatures are shown in **Supplementary Fig. 8a**.

**Figure 6.**
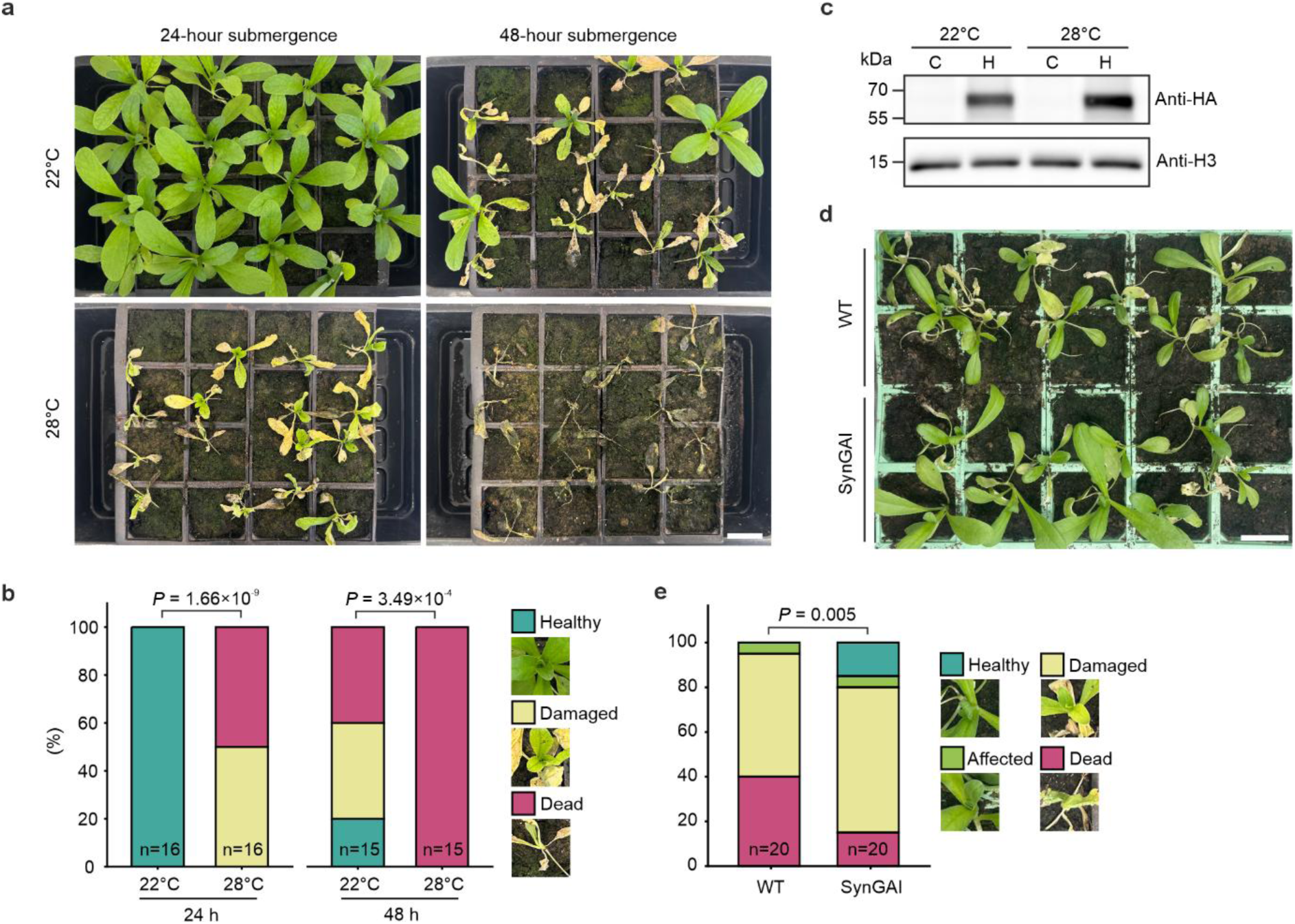
SynGAI improves submergence tolerance in *Camelina sativa* at elevated temperature. (**a**) Representative phenotypes of two-week-old wild-type (WT) *Camelina sativa* following 24 h or 48 h of complete submergence at 22°C or 28°C and seven days of recovery. Scale bar, 4 cm. (**b**) Quantification of flooding-tolerance phenotypes shown in **a**. Plants were classified as healthy, damaged or dead following recovery (n = 15–16 plants per condition). The proportion of healthy plants was compared between 22°C and 28°C after 24 h of submergence, whereas the proportion of dead plants was compared between temperatures after 48 h, using one-sided Fisher’s exact tests without correction for multiple comparisons. Exact *P* values are shown. (**c**) Western blot analysis of HA-tagged SynGAI accumulation in transgenic *C. sativa* under control (C) or hypoxic (H) conditions at 22°C and 28°C. Histone H3 was used as a loading control. (**d**) Representative phenotypes of WT and SynGAI transgenic *C. sativa* plants following submergence at elevated temperature and subsequent recovery. Scale bar, 4 cm. (**e**) Quantification of flooding-tolerance phenotypes shown in **d**. Plants were classified as healthy, affected (intermediate growth), damaged (severely reduced growth) or dead following recovery (n = 20 plants per genotype). Recovery phenotypes were assigned ordinal scores from 0 (dead) to 3 (healthy), and differences between WT and SynGAI plants were assessed using a two-sided, batch-stratified exact rank permutation test (*P* = 0.005).

Western blotting detected HA-tagged SynGAI under the tested oxygen and temperature combinations (**Fig. 6c**). Following warm submergence, transgenic plants exhibited improved recovery phenotypes compared with WT (**Fig. 6d, e**; **Supplementary Fig. 8b**). Across two experimental batches, a comparison based on ordered recovery categories, from dead to healthy, supported a difference between WT and SynGAI (**Fig. 6e**). Additional recovery images and pre-submergence phenotypes are shown in **Supplementary Fig. 8b, c**. These data provide preliminary evidence of improved warm-submergence performance in Camelina.

## Discussion

Our study demonstrates that submergence tolerance in Arabidopsis depends strongly on temperature. Recovery was favoured at 4°C and severely impaired at 28°C, while a core hypoxia-responsive transcriptional programme remained broadly activated across all three temperatures (**Fig. 1b, c**, **Fig. 2e**). Temperature therefore influences plant outcomes through processes extending beyond the simple induction of canonical low-oxygen genes. Differences in metabolic demand, carbon availability and recovery-associated injury may contribute, although these possibilities require direct physiological testing.

Comparative transcriptomics highlighted hormone-associated transcriptional regulation, cell-wall functions and metabolism during warm submergence (**Fig. 2f**, **Supplementary Table 2**). GA, auxin and BR signalling have established roles in temperature-dependent growth regulation under aerobic conditions^15, 16, 26, 36^. Our findings suggest that components of these growth-regulatory networks remain responsive to elevated temperature during submergence, with warming partially alleviating their submergence-induced transcriptional repression (**Fig. 3a, b**, **Supplementary Figs. 1–5**)^15, 16, 26^. Such crosstalk may compromise the coordination between growth regulation and metabolic resource availability under submergence. The greater petiole elongation observed at 28°C under illuminated submergence provides corresponding evidence of enhanced growth. However, whether similar growth responses occur in natural settings where water turbidity inhibits overall photosynthesis, remains untested. Furthermore, plants rapidly develop severe injury under these conditions^51^, thus limiting the assessment of growth.

The improved survival of the GA-insensitive *gai* mutant offers functional evidence that growth restraint can accompany enhanced recovery from warm submergence (**Fig. 3e, f**). This finding is consistent with the previously reported negative correlation between underwater petiole elongation and submergence tolerance across natural Arabidopsis accessions^52^. A similar growth-restraining strategy operates in rice, where SUBMERGENCE 1A (SUB1A) limits GA-dependent elongation by promoting the accumulation of SLENDER RICE 1 (SLR1) and SLR1-LIKE 1 (SLRL1), two DELLA and DELLA-like growth repressors, respectively, in rice^53^. Given the extensive crosstalk between DELLA-mediated growth regulation and auxin- and BR-associated signalling networks, the improved submergence tolerance of *gai* may reflect changes in multiple growth-regulatory pathways^32, 42, 43^. Future work using hormone reporters, GA or BR perturbations and direct measurements of energy status could test whether increased growth demand contributes to stress sensitivity.

We developed SynGAI to improve warm-submergence tolerance through conditional growth repression, while minimising growth penalties under favourable conditions. Conditional regulation has previously been exploited to mitigate trade-offs associated with engineering plant stress tolerance. For example, stress-inducible expression of DREB1A enhanced tolerance to multiple abiotic stresses while minimising the growth penalties associated with its constitutive expression^54^. Engineering of hormone perception and environmentally responsive physiological processes has further demonstrated the potential of synthetic biology to improve drought tolerance and optimise the balance between carbon assimilation and water use^55, 56^.

Recent advances in plant synthetic biology have expanded these capabilities through programmable genetic circuits, enabling spatial control of plant development, stable reprogramming of gene expression and integration of multiple environmental signals^46, 57, 58, 59^. Orthogonal circuits consisting of cross-kingdom components have been assembled and optimised to control gene expression in response to oxygen and temperature fluctuations separately^60, 61, 62^. Our current approach instead combines cis-genic temperature- and oxygen-responsive regulation at transcriptional, translational and posttranslational levels to conditionally interfere with endogenous growth-regulatory pathways. The resulting multilayer genetic circuit extends environmental signal integration to the conditional regulation of plant growth and metabolism, and thus impact stress physiology.

The *Camelina sativa* experiments further extended our synthetic biology approach towards agricultural application, demonstrating its potential beyond the model species *Arabidopsis thaliana* in an oilseed crop grown in soil under more realistic flooding conditions. SynGAI plants showed better ordered recovery scores than WT under the conditions tested (**Fig. 6d, e**), supporting potential transferability within Brassicaceae. However, the magnitude, consistency and agronomic significance of the effect require independent validation. Crop deployment would also require evaluation of growth and yield under favourable conditions, repeated or fluctuating flooding events, and temperature regimes appropriate to each species. Both heat-responsive transcription and oxygen-sensitive degradation may need retuning to avoid activation under normal developmental hypoxia.

Together, our findings highlight the potential of harnessing environmental signalling crosstalk through multilayer synthetic genetic circuits to mitigate physiological trade-offs associated with plant adaptation to complex environmental challenges.

## Methods

### Plant materials and growth conditions

*A. thaliana* Columbia-0 (Col-0) was used as wild-type ecotype. Arabidopsis seeds of the *gai* mutant and DR5::GUS reporter line were kindly provided by Dr. Zhe Ji from Prof. Nicholas Harberd group and Prof. Lars Østergaard’s group at University of Oxford and were in the Col-0 genetic background. For *in vitro* plant growth, sterilized seeds were sown on half-strength MS (Duchefa) medium, supplemented with 1% (w/v) sucrose and 0.8% (w/v) agar, adjusted to pH 5.8, in either transparent autoclavable polycarbonate vessels or square Petri plates, stratified and grown at 22°C with a 16 h light/8 h dark photoperiod and 120 μmol photons m^-2^ s^-1^ intensity. *Camelina sativa* seeds were sown in a 1:1 (v/v) mixture of Sinclair Modular Seed compost and John Innes No. 3 compost, germinated at 22°C/20°C with a 16h photoperiod and 120 μmol photons m^-2^ s^-1^ intensity without stratification.

### Submergence treatment

For submergence assay *in vitro*, the two-week-old plants were pretreated in light with different temperatures for 8 hours as temperature acclimation and then submerged in deionized water and kept in the dark. After 1-4 days, the water was removed, and normal photoperiodic conditions (16 hours light/8 hours dark) were restored. Survival rate was measured 3-6 days after desubmergence. For RNA-seq analysis, above ground organs were harvested after 36 hours of submergence. For petiole-length measurements, plants were maintained under control or complete-submergence conditions at 22°C or 28°C in the light for five days. Third true leaves were collected immediately after treatment, and petiole lengths were measured.

For submergence treatment in soil, the two-week-old plants were submerged with approximately 14 litres of temperature-equilibrated tap water in black tanks for 24 to 48 hours, with control plants maintained at dark only for the longest duration of the treatment. After the treatment, plants were moved to aerobic photoperiodic growth condition. Survival was measured six days after desubmergence.

### RNA-seq and differential gene expression analysis

RNA-seq was performed by Novogene using an Illumina NovaSeq 6000 platform to generate 150-bp paired-end reads. Raw read quality was assessed using FastQC v0.11.9, and adapter sequences were removed using Trim Galore v0.6.5. Trimmed reads were aligned to the *Arabidopsis thaliana* reference genome (TAIR10) using STAR v2.7.10, and gene-level counts were generated using featureCounts from the Subread package v2.0.4. Differential gene expression analysis was performed using DESeq2 in R v4.4.2, with normalization using the default median-of-ratios method.

### Transcriptomic data analysis and visualisation

PCA (**Fig. 2b**) was performed on regularized log-transformed gene counts using DESeq2, with blind = TRUE. The 2,000 genes with the highest variance across samples were used for PCA through the plotPCA function. Samples were annotated by temperature and treatment, and the percentages of variance explained by the first two principal components were reported.

Venn diagrams (**Fig. 2c, d**) were generated using the R package ggVennDiagram to summarise the numbers of differentially expressed genes unique to and shared among the indicated pairwise comparisons. Upregulated genes were defined by log₂ fold change > 2 and downregulated genes by log₂ fold change < −2, with an adjusted *P*-value < 0.01 in both cases.

The heatmap showing the expression patterns of core hypoxia-responsive genes (**Fig. 2e**) was generated using the R package ComplexHeatmap. Of the 49 core hypoxia-responsive genes^63^, 42 showing greater than twofold induction under flooding at 22°C relative to the corresponding air control were included in the heatmap. For the remaining comparisons, differential expression was displayed when |log₂ fold change| ≥ 1 and adjusted *P* ≤ 0.05; values not meeting these criteria were shown in white.

For GO enrichment analysis shown in **Fig. 2f**, genes were selected that showed strong induction under flooding at 28°C relative to 22°C (log₂ fold change > 1.5 and adjusted P < 0.01), but limited or no corresponding induction under air conditions (log₂ fold change < 0.5). Equivalent criteria were applied to the 4°C versus 22°C comparisons for **Fig. 2g**. The resulting gene list was analysed using g:Profiler (g:GOSt) (https://biit.cs.ut.ee/gprofiler/gost), with *Arabidopsis thaliana* selected as the reference organism and all other parameters left at their default settings. The default annotated-gene background and g:SCS multiple-testing correction were used, with a corrected *P*-value threshold of 0.05. Significantly enriched biological process terms were exported and visualised in R using the ggplot2 package. Gene ratio was calculated as the number of genes associated with each enriched GO term divided by the total number of genes in the corresponding input gene list, and enrichment significance was displayed as −log₁₀(adjusted *P* value). Closely overlapping or redundant GO terms representing the same biological process were removed before plotting to improve clarity.

### Histochemical GUS staining

Histochemical β-glucuronidase (GUS) staining was performed following previously described method^64^, with minor modifications. *Arabidopsis thaliana* DR5::GUS reporter seedlings were maintained under control conditions or subjected to submergence for 24 h at 22°C or 28°C. Following treatment, seedlings were fixed in cold 90% (v/v) acetone at −20°C for 1 h and washed two to three times with 100 mM phosphate buffer. Samples were subsequently incubated in GUS staining solution containing 100 mM phosphate buffer (pH 7.0), 10 mM EDTA, 0.1% (v/v) Triton X-100, 0.5 mM potassium ferricyanide, 0.5 mM potassium ferrocyanide and 1 mM 5-bromo-4-chloro-3-indolyl-β-D-glucuronide (X-Gluc). Following vacuum infiltration, samples were incubated at 37°C in darkness for 48 h. Chlorophyll was removed through repeated washes with 96% (v/v) ethanol, and stained samples were maintained in 70% (v/v) ethanol before imaging under a Stemi 508 stereomicroscope (ZEISS, Germany).

### Expression analysis of hormone-associated genes

Selected genes associated with gibberellin (GA), auxin, and brassinosteroid (BR) pathways were arranged by their biological function in the corresponding pathway diagrams. Expression patterns were visualised in R using ggplot2, with each gene represented by a circle divided into sectors corresponding to the indicated comparisons. Results meeting both adjusted *P* ≤ 0.05 and |log₂ fold change| ≥ 1 were coloured. Magenta and green indicated up- and downregulation, respectively, with colour intensity representing log₂ fold change and the colour scale capped at ±3. All other results, including missing values, were shown in white. Exported plots were manually arranged into hormone pathway schematics using CorelDRAW 2025, which was also used for final figure assembly.

### Cloning and transformation

For synthetic constructs C1–C7, the designed promoter, 5′ untranslated region (5′UTR), and coding region were synthesised in the pMA backbone vector by Thermo Fisher GeneArt. The promoter, 5′UTR, and coding-region fragments were assembled into pDGB3_alpha2 and subsequently into the destination vector pDGB3_omega2_OLE1_RFP using the GoldenBraid 4.0 cloning system^65, 66^. Detailed sequence information for each construct is provided in **Supplementary Table 4**. The pDGB3_alpha2 vectors were introduced into *Agrobacterium tumefaciens* by electroporation for transient transformation of *Nicotiana benthamiana*. The destination vector pDGB3_omega2_OLE1_RFP was introduced into *A. tumefaciens* for stable transformation of *Arabidopsis thaliana* and *Camelina sativa*.

Arabidopsis Col-0 plants were transformed using the floral dip method^67^. Developing inflorescences were immersed in an *Agrobacterium* suspension containing 5% (v/v) sucrose and 0.02% (v/v) Silwet L-77, and plants were subsequently returned to normal growth conditions for seed production^67^. Primary transformants (T1) were selected based on RFP fluorescence in seeds. Fluorescent T2 segregants, presumed to carry the transgene, were used for the submergence experiments, while non-fluorescent segregants from the same T2 population were used as controls, as both groups were derived from the same segregating population and grown under identical conditions.

For stable transformation of *Camelina sativa*, flowering plants were transformed by Agrobacterium-mediated floral dip with vacuum infiltration, based on established Camelina transformation procedures. Inflorescences were immersed in the *Agrobacterium* suspension and subjected to vacuum infiltration to facilitate penetration of the bacterial suspension into floral tissues. Plants were then returned to normal growth conditions and allowed to set seed^68^. T1 seeds were screened for RFP fluorescence, and fluorescent progeny were selected for subsequent experiments.

### Agrobacterium-mediated transient transformation in *Nicotiana benthamiana* and treatment of leaf discs

pDGB3_alpha2 vectors were introduced into *Agrobacterium tumefaciens* by electroporation. Transformed cultures were grown in 50 mL Luria–Bertani (LB) medium supplemented with kanamycin, rifampicin and gentamicin at 28°C for 24 h. Cells were harvested by centrifugation at 4,000 rpm for 10 min and resuspended in infiltration buffer containing 10 mM MgCl₂ and 100 μM acetosyringone to a final OD₆₀₀ of 0.8. Bacterial suspensions were incubated at room temperature in the dark for 2 h before infiltration into fully expanded leaves of *N. benthamiana* using a 1 mL needleless syringe.

At two days after infiltration, leaf discs (10 mm in diameter) were collected from the central regions of infiltrated leaves. For each construct, discs from the same leaf of the same plant were allocated across treatments to minimise variation in transient expression. One leaf disc per sample was placed in a 1.5 mL microcentrifuge tube containing 1.5 mL of water. Samples were incubated for 5 h at either 22°C or 28°C under air or low-oxygen conditions, with temperature controlled using a heating block. For low-oxygen treatments, the heating block was enclosed in an autoclave bag connected to a gas mixer supplying 1% oxygen. Air controls were treated using the same setup without connection to the gas mixer. The four treatment groups were 22°C air, 28°C air, 22°C hypoxia, and 28°C hypoxia. Following treatment, leaf discs were collected for protein extraction and luciferase measurements.

### Luciferase measurements

Total proteins were extracted from one tobacco leaf disc (10 mm in diameter) in 100 μL of 1× passive lysis buffer (Promega). The Nano-Glo® Luciferase Assay System (Promega) was used to measure the activity of NanoLuc® luciferase enzyme. For each measurement, 6 μL of protein extract was mixed with 30 μL of prepared Nano-Glo reagent in a tube, and luminescence was measured using a luminometer (Promega). Total protein concentration was determined using a Bradford assay by mixing 2 μL of protein extract with 200 μL of Bradford reagent. Luminescence was normalized to the amount of total protein in each luciferase assay. Luciferase signal was normalized based on total protein concentration using Bradford assay^69^.

### Protein extraction

Approximately 50 mg of plant material, 7-day-old Arabidopsis seedlings or Camelina leaf sample, was collected and gently blotted with tissue paper to remove excess moisture before weighing. Samples were transferred to 2 mL safe-lock tubes containing a large steel bead and immediately frozen in liquid nitrogen. Frozen tissue was homogenised to a fine powder using a TissueLyser at 20 Hz for 2 min and maintained on ice thereafter.

Protein extraction buffer was prepared fresh and kept on ice. The buffer contained 100 mM Tris-HCl (pH 6.8), 10% (v/v) glycerol, 1% (w/v) SDS, 0.1% (v/v) Triton X-100 and 5 mM EDTA. Immediately before use, DTT was added to a final concentration of 10 mM and one cOmplete Mini EDTA-free protease inhibitor tablet was dissolved in 10 mL extraction buffer. For each sample, 300 µL extraction buffer was added to the frozen tissue powder. Samples were vortexed thoroughly and incubated on ice for 20 min before centrifugation at 16,000 × g for 20 min at 4°C. A 200 µL aliquot of the clarified supernatant was transferred to a fresh tube as protein samples.

### SDS-PAGE and immunoblotting

For SDS-PAGE, 80 µL protein extract was mixed 1:1 (v/v) with 2× protein loading buffer containing 100 mM Tris-HCl (pH 6.8), 2% (w/v) SDS, 20% (v/v) glycerol, 200 mM DTT and bromophenol blue. Samples were denatured at 70°C for 5–10 min. Proteins were separated using 12% SDS-PAGE gels. Equal total volumes were loaded into each sample well. Immediately before loading, samples and pre-stained protein ladders were centrifuged at 12,000 × g for 2 min at room temperature. For the left-most lane, 5 µL pre-stained protein ladder was mixed with 1× SDS-PAGE loading buffer to match the total sample loading volume. When unused lanes remained on the right-hand side of the gel, an additional 2 µL pre-stained protein ladder was loaded immediately adjacent to the last sample lane, again adjusted to the same final loading volume with 1× loading buffer.

Electrophoresis was initially performed at 110 V for approximately 30 min, until the samples had entered the resolving gel and separation of the pre-stained protein ladder was visible. The voltage was then increased to a maximum of 180 V and electrophoresis was continued until sufficient protein separation was achieved.

Following electrophoresis, proteins were transferred to a PVDF membrane by wet transfer for 1 h under cold conditions. Membranes were blocked in 5% (w/v) skimmed milk prepared in TBS-T. HA-tagged proteins were detected using mouse monoclonal anti-HA antibody (Merck, H9658) diluted 1:5,000 in blocking buffer, followed by HRP-conjugated goat anti-mouse IgG (H+L) secondary antibody (Thermo Fisher Scientific, 32430) diluted 1:600 in blocking buffer. Histone H3 was used as a loading control and detected using HRP-conjugated anti-Histone H3 antibody (Abcam, ab209023) diluted 1:10,000 in blocking buffer. Chemiluminescent signals were detected using an ImageQuant LAS 4000 imaging system.

### Carbohydrate extraction and quantification

Soluble sugars and starch were extracted and quantified using a previously described method^70,71^. Frozen plant material was ground to a fine powder using a pre-cooled mortar and pestle. Empty 1.5-mL screw-cap reaction tubes were pre-weighed before harvesting the sample. The tubes were then weighed again, and the difference between the two measurements was used to determine the exact fresh weight of tissue used for each sample.

Soluble carbohydrates were extracted by adding 1 mL of 80% (v/v) ethanol to each sample. Tubes were sealed and incubated at 80°C for 30 min. Following centrifugation at 14,000 rpm for 5 min, the supernatant was transferred to a new reaction tube and evaporated to dryness using a Vacufuge concentrator. The dried soluble fraction was subsequently resuspended in 200 µL ddH₂O for quantification of glucose, fructose and sucrose.

The remaining insoluble pellet was retained for starch determination. Pellets were washed twice with 80% ethanol and ddH₂O to remove residual soluble carbohydrates. Following washing, 200 µL ddH₂O was added to each pellet and the samples were autoclaved at 121°C for 40 min to gelatinise the starch. Starch was then hydrolysed by adding 200 µL of an enzyme mixture containing 5 U α-amylase, 5 U amyloglucosidase and 200 mM sodium acetate buffer (pH 4.8). Samples were incubated at 37°C for at least 4 h, after which the enzymes were heat-inactivated at 95°C for 10 min.

Glucose, fructose and sucrose in the soluble fraction, and glucose released following starch hydrolysis, were quantified using coupled enzymatic spectrophotometric assays^72^. Carbohydrate contents were calculated relative to the exact fresh weight of tissue used for extraction and expressed as µmol g⁻¹ FW^70, 71, 72^.

### Statistical analyses

All the statistical analyses were performed using R Statistical Software (v4.4.2, Foundation for Statistical Computing, Vienna, Austria), except for GO enrichment analysis, which was performed using g:Profiler (g:GOSt). Details of the statistical methods and significance thresholds are provided in the corresponding Methods sections.

## Additional software

Graphs were generated using R statistical software. Protein band intensity, plant rosette area and leaf length were quantified using Fiji ImageJ. Pathway schematics and final figure layouts were prepared using CorelDRAW 2025.

## Author contributions

Conceptualization: YH, FL Methodology: YH

Investigation: YH, YS, XC, MFS, VS Visualization: YH

Funding acquisition: FL, YH Project administration: FL Supervision: FL

Writing – original draft: YH Writing – review & editing: YH, FL

## Data availability

The RNA-seq raw sequencing data generated in this study have been deposited in the NCBI Sequence Read Archive (SRA) under BioProject ID: PRJNA1569695. The data are currently under embargo and will be made publicly available upon publication.

