## Supplementary Figures and Tables for "Engineering conditional interference of gibberellin signalling to enhance warm-submergence tolerance in plants"

### Supplementary Information

The following Supplementary Information is available for this article:

**Supplementary Fig. 1.** Elevated temperature alters the expression of genes involved in GA metabolism and signalling during submergence.

**Supplementary Fig. 2.** Temperature-dependent transcriptional regulation of auxin metabolism and signalling during submergence

**Supplementary Fig. 3.** Elevated temperature reshapes auxin homeostasis and auxin-associated transcriptional responses during submergence.

**Supplementary Fig. 4.** Elevated temperature alters the expression of genes involved in brassinosteroid metabolism and signalling during submergence.

**Supplementary Fig. 5.** Temperature-dependent transcriptional regulation of brassinosteroid metabolism and signalling under control and submergence conditions.

**Supplementary Fig. 6.** The GA-insensitive *gai* mutant exhibits a more compact rosette phenotype than Col-0.

**Supplementary Fig. 7.** Additional characterisation of SynGAI transgenic *Arabidopsis thaliana* lines under control and submergence conditions.

**Supplementary Fig. 8.** Additional phenotypic characterisation of wild-type and SynGAI transgenic *Camelina sativa* plants.

**Supplementary Table 1.** Differentially expressed genes identified by RNA sequencing across temperature and submergence conditions.

**Supplementary Table 2.** Gene Ontology (GO) enrichment analysis of genes specifically induced by elevated temperature (28°C versus 22°C) under submergence conditions, corresponding to **Fig. 2f**.

**Supplementary Table 3.** Gene Ontology (GO) enrichment analysis of genes specifically induced by low temperature (4°C versus 22°C) under submergence conditions, corresponding to **Fig. 2g**.

**Supplementary Table 4.** Synthetic constructs used in this study.

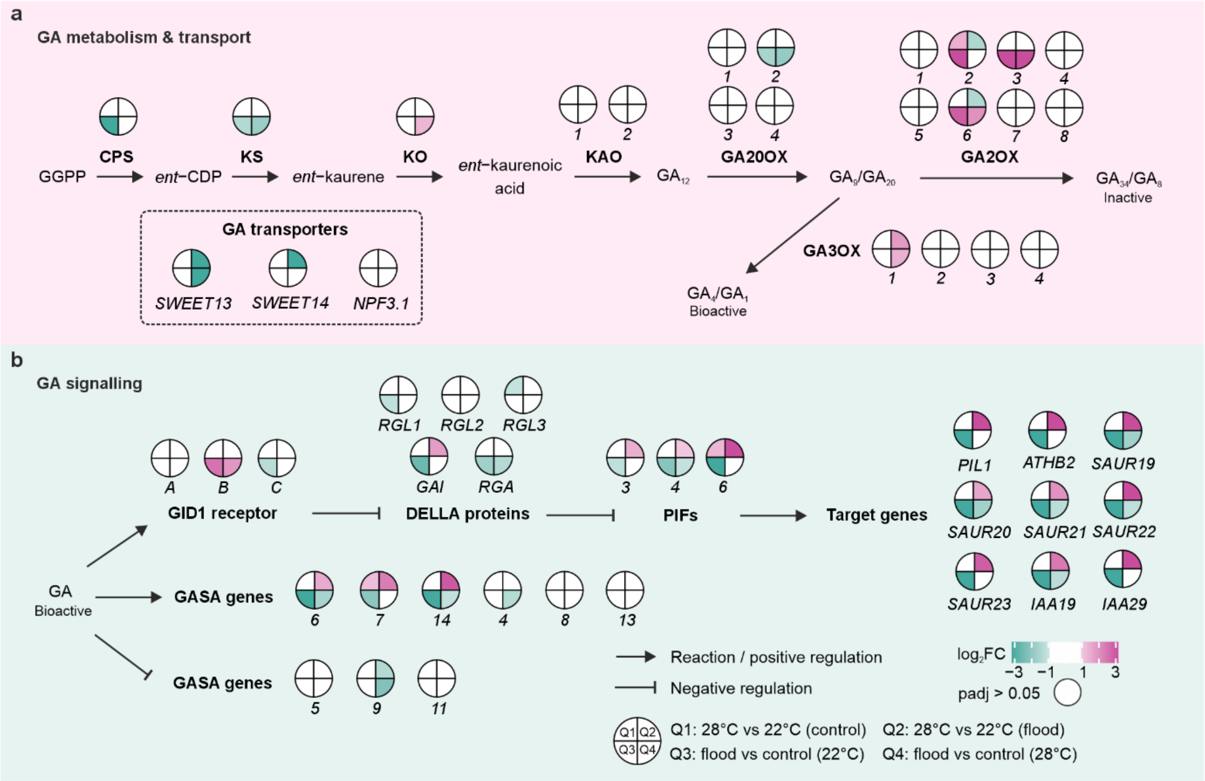


**Supplementary Fig. 1. Elevated temperature alters the expression of genes involved in GA metabolism and signalling during submergence.** (**a**) Transcriptional regulation of genes involved in gibberellin (GA) biosynthesis, deactivation and transport. (**b**) Transcriptional regulation of components of the GID1–DELLA signalling pathway and selected downstream target genes. Each gene is represented by a circle divided into four sectors corresponding to the indicated comparisons: 28°C versus 22°C under control conditions, 28°C versus 22°C under flooding conditions, flooding versus control at 22°C, and flooding versus control at 28°C. Magenta and teal indicate up- and downregulation, respectively, with colour intensity representing $\log_2$ fold change. Genes meeting both adjusted $P \leq 0.05$ and $|\log_2 \text{ fold change}| \geq 1$ are coloured; all other results, including missing values, are shown in white. Arrows indicate reaction steps or positive regulation, whereas blunt-ended lines indicate negative regulation.

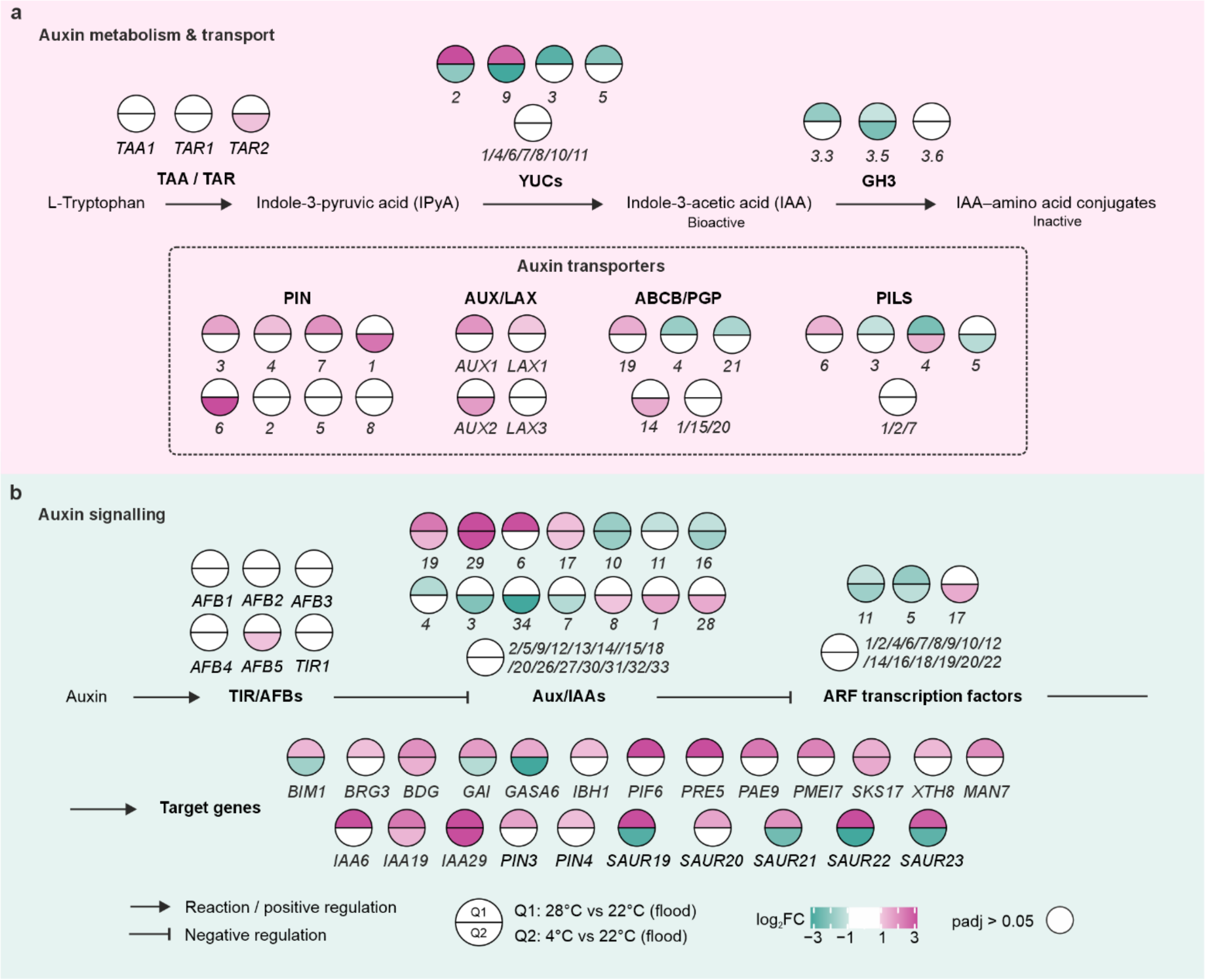



**Supplementary Fig. 2. Temperature-dependent transcriptional regulation of auxin metabolism and signalling during submergence.** (**a**) Transcriptional regulation of genes involved in auxin biosynthesis, conjugation and transport. (**b**) Transcriptional regulation of components of the TIR1/AFB–Aux/IAA–ARF signalling pathway and selected downstream target genes. Each gene is represented by a circle divided into two halves: the upper half shows submerged plants at 28°C versus 22°C, and the lower half shows submerged plants at 4°C versus 22°C. Magenta and teal indicate up- and downregulation, respectively, with colour intensity representing $\log_2$ fold change. Genes meeting both adjusted $P \leq 0.05$ and $|\log_2 \text{ fold change}| \geq 1$ are coloured; all other results, including missing values, are shown in white. Arrows indicate reaction steps or positive regulation, whereas blunt-ended lines indicate negative regulation.

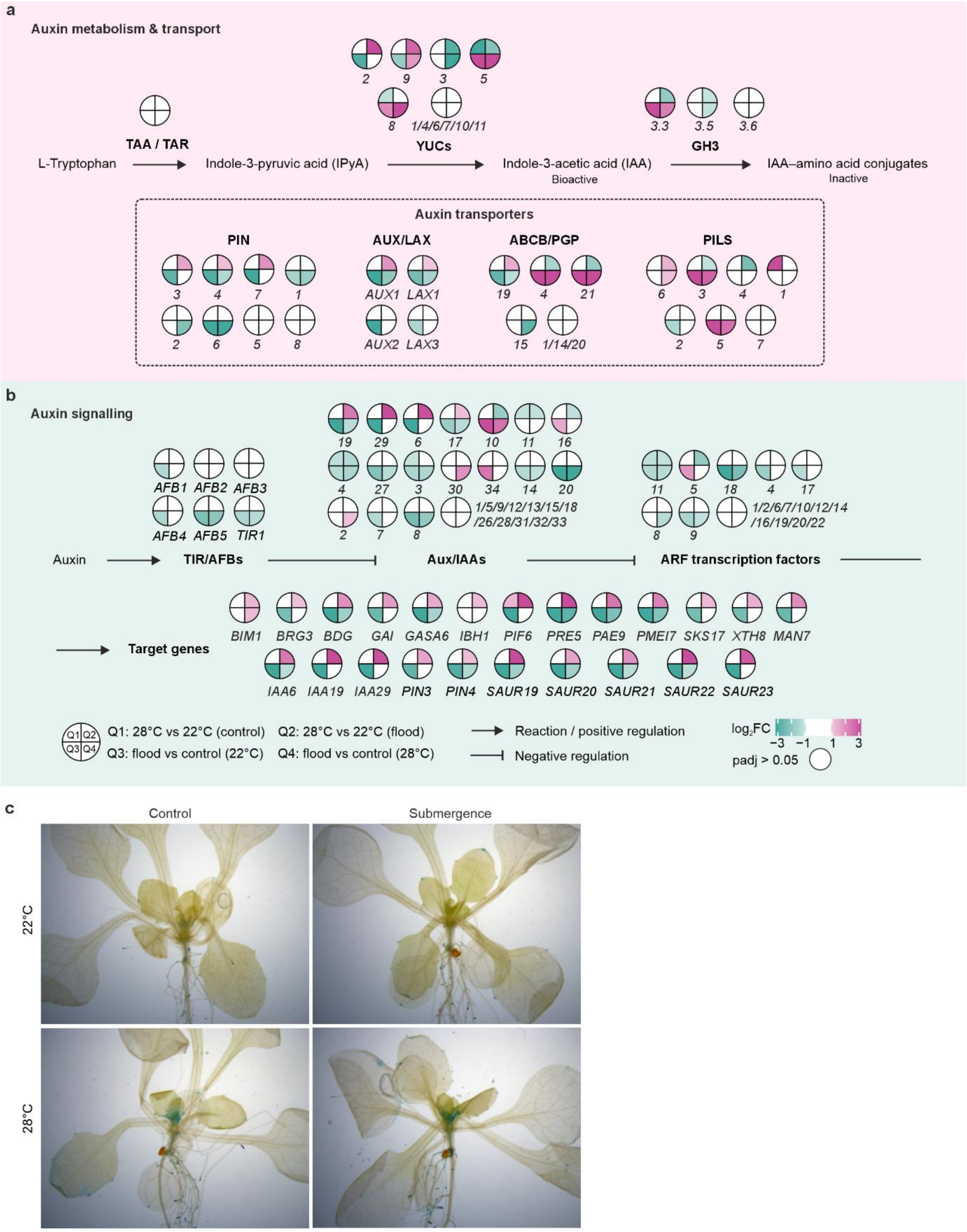


**Supplementary Fig. 3. Elevated temperature reshapes auxin homeostasis and auxin-associated transcriptional responses during submergence.** (**a**) Transcriptional regulation of genes involved in auxin biosynthesis, conjugation and transport. (**b**) Transcriptional regulation of components of the TIR1/AFB–Aux/IAA–ARF signalling pathway and selected downstream target genes. For **a** and **b**, each gene is represented by a circle divided into four sectors corresponding to the indicated comparisons: 28°C versus 22°C under control conditions, 28°C versus 22°C under flooding conditions, flooding versus control at 22°C, and flooding versus control at 28°C. Magenta and teal indicate up- and downregulation, respectively, with colour intensity representing $\log_2$ fold change. Genes meeting both adjusted $P \leq 0.05$ and $|\log_2 \text{ fold change}| \geq 1$ are coloured; all other results, including missing values, are shown in white. Arrows indicate reaction steps or positive regulation, whereas blunt-ended lines indicate negative regulation. (**c**) Representative histochemical GUS staining of DR5::GUS reporter plants under control and submergence conditions at 22°C and 28°C, showing spatial patterns of auxin-responsive reporter activity.

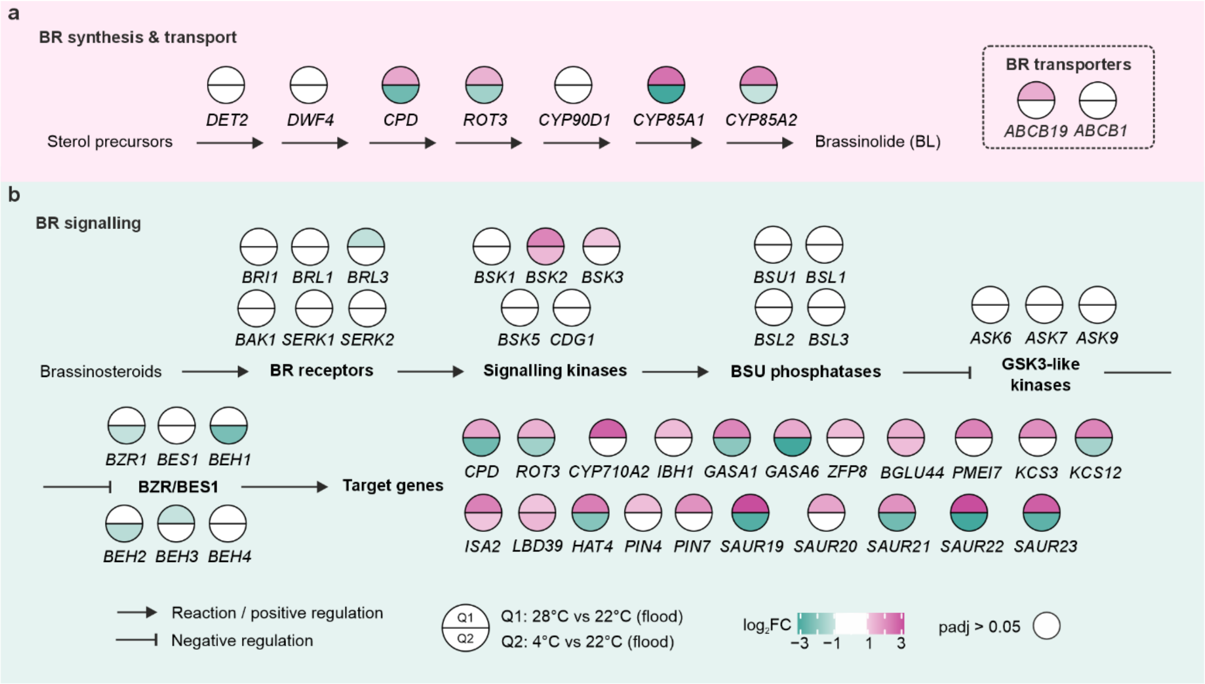


**Supplementary Fig. 4. Elevated temperature alters the expression of genes involved in brassinosteroid metabolism and signalling during submergence.** (**a**) Transcriptional regulation of genes involved in brassinosteroid (BR) biosynthesis. (**b**) Transcriptional regulation of components of the BR perception and signalling pathway and selected downstream BR-responsive genes. Each gene is represented by a circle divided into two halves: the upper half shows submerged plants at 28°C versus 22°C, and the lower half shows submerged plants at 4°C versus 22°C. Magenta and teal indicate up- and downregulation, respectively, with colour intensity representing $\log_2$ fold change. Genes meeting both adjusted $P \leq 0.05$ and $|\log_2 \text{ fold change}| \geq 1$ are coloured; all other results, including missing values, are shown in white. Arrows indicate reaction steps or positive regulation, whereas blunt-ended lines indicate negative regulation.

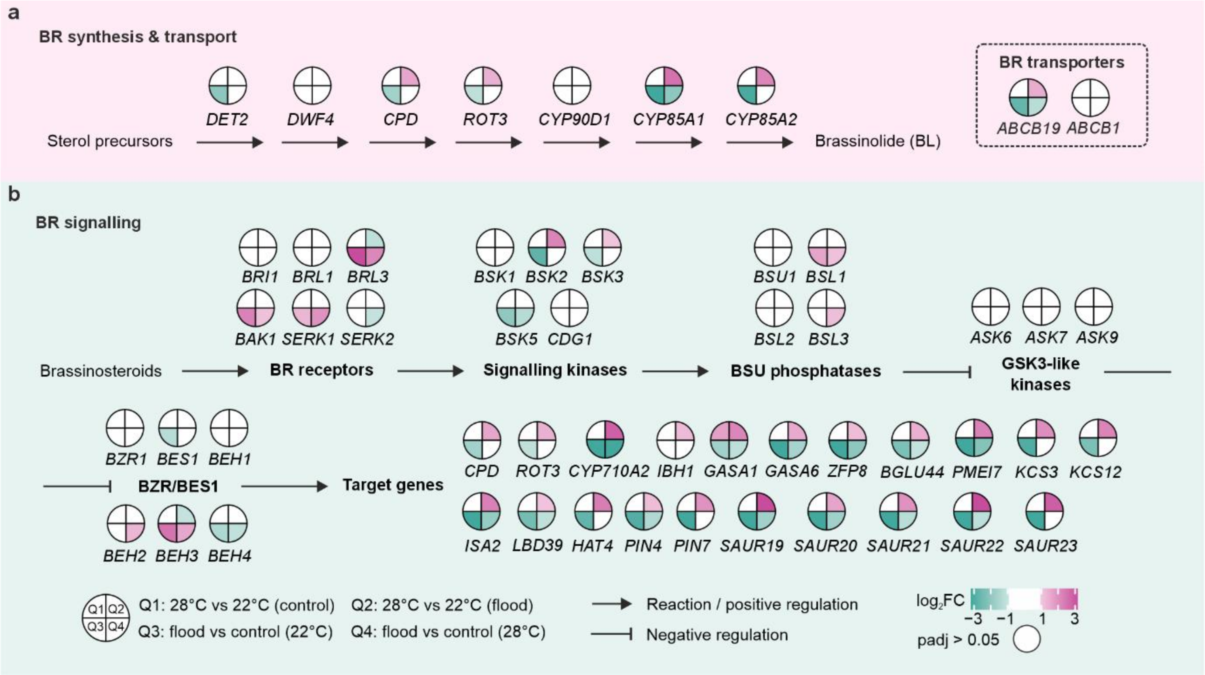


**Supplementary Fig. 5. Temperature-dependent transcriptional regulation of brassinosteroid metabolism and signalling under control and submergence conditions.** (**a**) Transcriptional regulation of genes involved in brassinosteroid (BR) biosynthesis. (**b**) Transcriptional regulation of core components of the BR signalling pathway and selected downstream BZR1/BES1-associated target genes. Each gene is represented by four sectors corresponding to the indicated comparisons between temperature and flooding conditions. Magenta and teal indicate up- and downregulation, respectively, with colour intensity representing $\log_2$ fold change. Genes meeting both adjusted $P \leq 0.05$ and $|\log_2 \text{ fold change}| \geq 1$ are coloured; all other results, including missing values, are shown in white. Arrows indicate reaction steps or positive regulation, whereas blunt-ended lines indicate negative regulation.

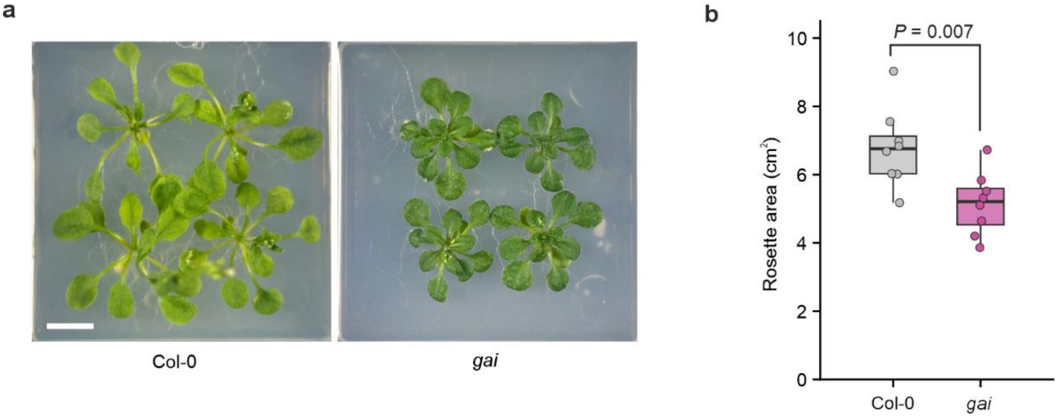


**Supplementary Fig. 6. The GA-insensitive *gai* mutant exhibits a more compact rosette phenotype than Col-0.** (**a**) Representative phenotypes of non-submerged control Col-0 and *gai* plants from the experiment shown in **Fig. 3e**. (**b**) Quantification of rosette area of the control plants shown in **a**. Boxes indicate the median and interquartile range, and individual biological replicates are shown as points (n = 8 plants per genotype). Statistical significance was assessed using a two-sided Welch's t-test ($P = 0.007$).

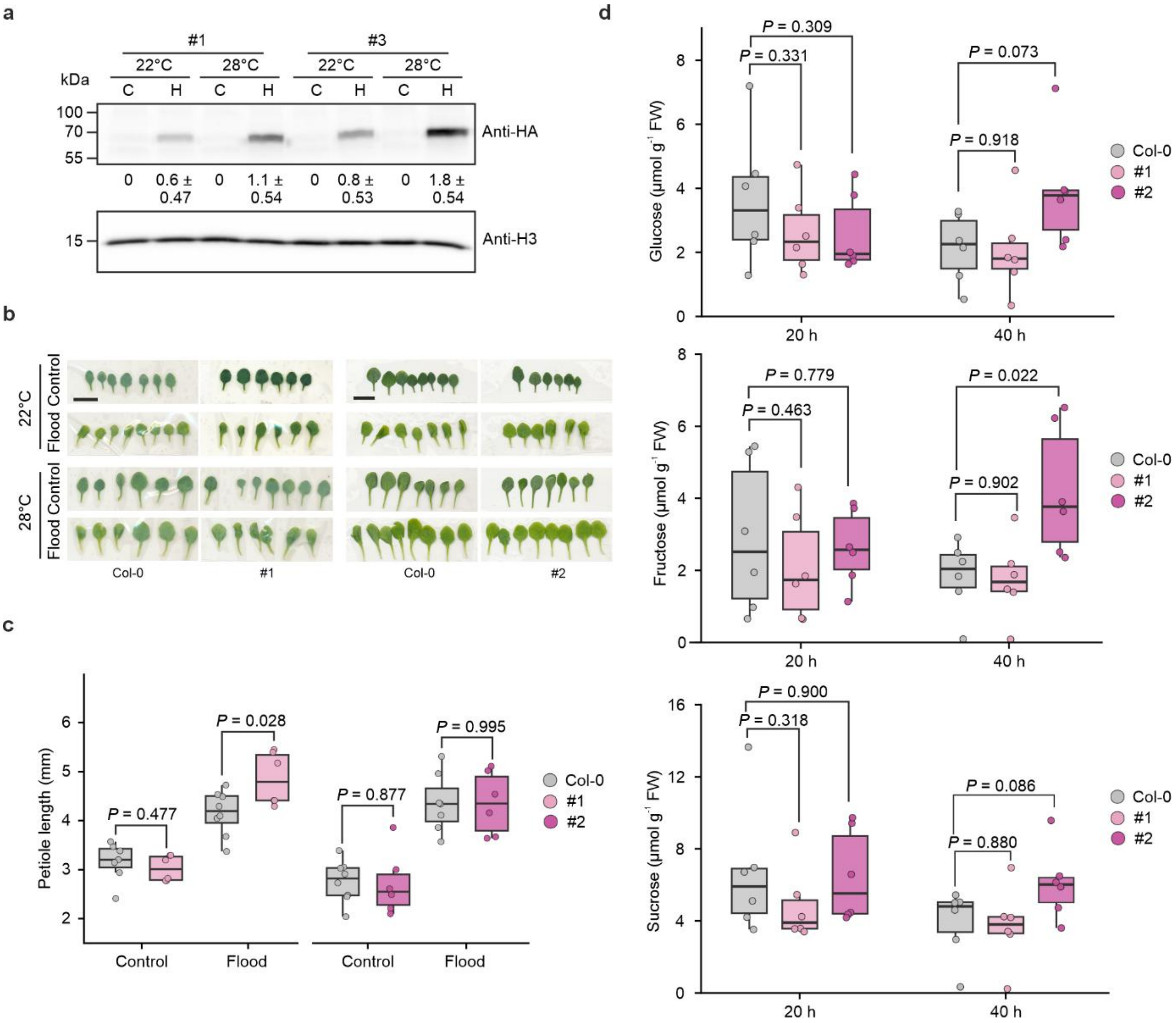


**Supplementary Fig. 7. Additional characterisation of SynGAI transgenic *Arabidopsis thaliana* lines under control and submergence conditions.** (**a**) Western blot analysis of HA-tagged SynGAI accumulation in two additional independent transgenic lines (#1 and #3) under control (C) or hypoxic (H; 1% $O_2$ for 5 h) conditions at 22°C and 28°C, complementing **Fig. 5b**. Histone H3 was used as a loading control. Relative SynGAI abundance was normalised to H3; values below the blots indicate mean ± s.d. from two independent experiments. (**b**) Representative true leaves of Col-0 and two independent SynGAI transgenic lines following six days under control or submergence conditions at 22°C and 28°C in the light, corresponding to the measurements in **Fig. 5e** and **Supplementary Fig. 7c**. Leaves were collected immediately after treatment without a recovery period. Scale bar, 1cm. (**c**) Quantification of petiole length at 22°C shown in **b**, complementing the 28°C measurements shown in **Fig. 5e.** (**d**) Glucose, fructose and sucrose contents in Col-0 and two independent SynGAI transgenic lines following 20 h and 40 h of submergence at 28°C in darkness, complementing the starch measurements shown in **Fig. 5f**. Carbohydrate contents are expressed as µmol glucose equivalents per gram fresh weight (FW). For **c** and **d**, boxes indicate the median and interquartile range, and individual biological replicates are shown as points. Each transgenic line was compared separately with Col-0 within the corresponding treatment or time point using two-sided Welch's t-tests without correction for multiple comparisons. Exact *P* values are shown.

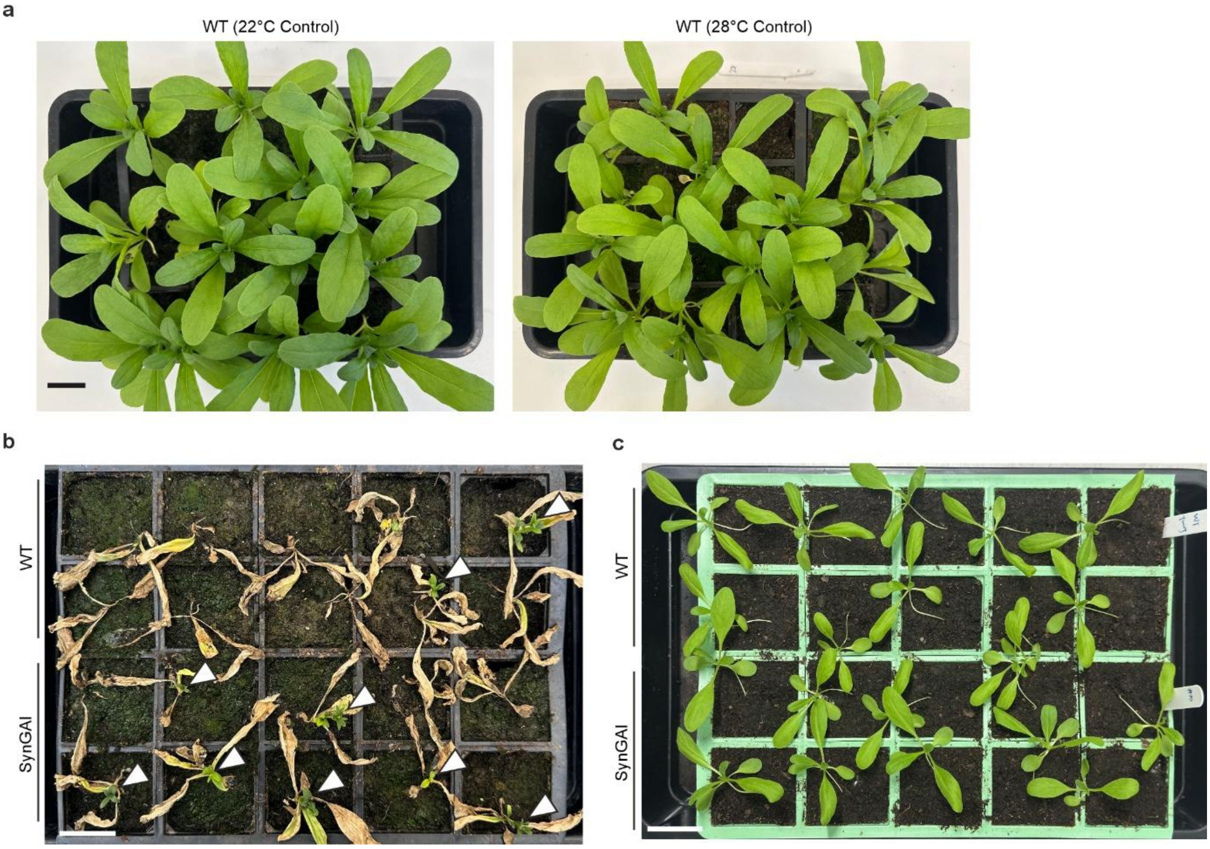


**Supplementary Fig. 8. Additional phenotypic characterisation of wild-type and SynGAI transgenic *Camelina sativa* plants.** (**a**) Representative phenotypes of non-submerged wild-type (WT) control plants at 22°C and 28°C, corresponding to the experiment shown in **Fig. 6a**. Two-week-old plants were maintained under control conditions for the duration of the submergence treatment, followed by an equivalent seven-day period corresponding to the recovery phase of submerged plants. (**b**) Additional representative phenotypes of WT and SynGAI transgenic plants following submergence and recovery, corresponding to **Fig. 6d**. Arrowheads indicate plants that survived submergence. (**c**) Representative phenotypes of WT and SynGAI transgenic plants before submergence, from the experiment shown in **Fig. 6d**.

### Supplementary Tables

**Supplementary Table 4. Synthetic constructs used in this study.** The table summarises the regulatory components and coding sequences of constructs C1–C7. Full nucleotide sequences are deposited in Zenodo.

| Construct | Description |
| --- | --- |
| C1: pHSE-35S UTR-*eGFP*-nLuc | Heat-responsive reporter construct comprising an HSE-containing promoter (pHSE), 35S 5′ UTR, eGFP and nLuc. |
| C2: p35S-HRPE-*PIF7* UTR-*eGFP*-nLuc | Hypoxia- and temperature-responsive reporter construct comprising the 35S promoter, HRPE, *PIF7* 5′ UTR, eGFP and nLuc. |
| C3: p35S-35S UTR-Cys2degron-*gai*-nLuc | Oxygen-responsive construct comprising the 35S promoter, 35S 5′ UTR and a Cys2 degron fused to the GA-insensitive gai coding sequence and nLuc. |
| C4: pHSE-HRPE-*PIF7* UTR-Cys2degron-*gai*-nLuc | Complete synthetic AND-gate construct comprising pHSE, HRPE, *PIF7* 5' UTR and a Cys2 degron fused to gai and nLuc. |
| C5: pHSE-*PIF7* UTR-Cys2degron-*gai*-nLuc | C4-derived construct lacking HRPE, retaining pHSE, *PIF7* 5' UTR and the Cys2 degron–gai–nLuc fusion. |
| C6: pHSE-HRPE-*PIF7* UTR-*gai*-nLuc | C4-derived construct lacking the Cys2 degron, retaining pHSE, HRPE, *PIF7* 5' UTR and gai–nLuc. |
| C7: pHSE-*PIF7* UTR-*gai*-nLuc | C4-derived construct lacking both HRPE and the Cys2 degron, retaining pHSE, *PIF7* 5' UTR and gai–nLuc. |
